# A stage-resolved single-cell atlas reveals age-dependent dynamics of zebrafish brain pericytes

**DOI:** 10.64898/2026.12.06.771664

**Authors:** Hua-Xing Zi, Tian-Yi Xie, Le Sun, Xiao-Lan Peng, Hong-Yu Li, Jia Li, Jiu-Lin Du

## Abstract

Brain pericytes are critical components of the neurovascular unit, essential for blood–brain barrier maintenance and neurovascular coupling. However, their transcriptional dynamics across development remain poorly defined. Here, we generated single-cell transcriptomic atlases of zebrafish brain pericytes from larval to adult stages, revealing age-dependent transcriptional changes. Early in development, pericytes engage in active intercellular communication and express growth-associated gene programs. As development proceeds, they transition toward enhanced metabolic activity alongside reduced inferred extrinsic cell–cell signaling. We further identified a transient Type-B pericyte state characterized by early-stage- and fibroblast-like transcriptional features and high *frzb* expression. Reporter imaging localized *frzb*+ pericytes to defined pericerebral vascular niches and showed that a subset entered the brain during later development. Together, this study provides transcriptomic and genetic resources for investigating brain pericyte maturation and reveals age-dependent changes in pericyte states, signaling, and spatial behavior.

## Introduction

Pericytes are mural cells located on the abluminal surface of small vessels, including precapillary arterioles, capillaries, and postcapillary venules in the brain [1–3]. They play a crucial role in maintaining brain homeostasis by supporting the formation of the blood–brain barrier (BBB) [2, 4–7]. As integral components of the BBB, pericytes contribute to its maturation, and their loss results in BBB leakage and cerebrovascular architectural disturbance [8–11]. Meanwhile, pericytes coordinate blood flow in response to neural activity by regulating neurovascular coupling and vascular tone [12–25]. Loss of pericytes has been linked to neurodegenerative diseases, including Alzheimer’s disease and vascular dementia [26–32]. Therefore, understanding the mechanisms underlying brain pericyte development is vital for elucidating cerebrovascular maturation and for guiding the development of potential neurotherapeutic strategies. However, how brain pericytes mature transcriptionally after their initial recruitment, how their cellular states change across developmental stages, and whether distinct transient states accompany this maturation remain unclear.

Previous studies have provided insights into the molecular and cellular mechanisms of brain pericyte development [11, 33–47]. At the molecular level, it is known that the expansion of the brain pericyte population during early development is regulated by endothelial cell (EC)-derived PDGFB and Notch signaling [11, 27, 33, 37, 40, 42, 43, 45]. At the cellular level, progenitors of brain pericytes originate from pericerebral vessels, migrate into the brain along blood vessels during early development, and subsequently undergo proliferation within the brain [33, 40, 42, 45]. Both intracerebral ingress and *in situ* proliferation contribute to expansion of the brain pericyte population [40, 45]. Notably, pericyte intracerebral ingress was observed primarily during early development in zebrafish, prompting the question of whether additional migration events occur at later developmental stages to support population expansion [45]. However, previous studies have primarily focused on early stages or a single developmental stage, leaving the full trajectory of brain pericyte maturation across development poorly defined.

Single-cell RNA sequencing (scRNA-seq) technology has emerged as a powerful tool for investigating cellular heterogeneity and the molecular mechanisms underlying cellular transformations during development [48, 49]. Previous studies have established single-cell atlases for cerebrovascular cells in humans, mice, and zebrafish, characterized their heterogeneity, and revealed that the transcriptional profiles of ECs and mural cells exhibit zonation along the artery-capillary-venule axis [46, 50–53]. Although these studies provide snapshots of pericyte states, the dynamic transcriptional landscape across development remains undefined.

Zebrafish offer unique advantages for *in vivo* monitoring of developmental dynamics owing to their optical transparency during larval and juvenile stages [54]. The establishment of zebrafish reporter lines by knock-in and transgenic methods for *in vivo* labeling of pericytes has enabled the real-time tracking of brain pericyte development and revealed key regulatory pathways involved [40, 42, 45, 55]. Given that the cellular and molecular mechanisms of brain pericyte development are relatively conserved from zebrafish to mammals [11, 40, 42, 43], zebrafish serve as a suitable model for studying this process.

To investigate the dynamics of brain pericytes throughout development, we generated stage-resolved single-cell transcriptomic atlases of zebrafish brain pericytes spanning larval to adult stages. scRNA-seq revealed age-dependent transcriptional changes: early pericytes engage in active intercellular communication and express growth-associated gene programs, whereas mature pericytes shift toward heightened metabolic activity and attenuated inferred extrinsic cell–cell communication. Integrating scRNA-seq with *in vivo* imaging and tissue clearing, we further identified a transient pericyte state with early-stage- and fibroblast-like transcriptional features and high expression of *frzb*. Reporter imaging localized *frzb*+ cells to defined pericerebral vascular niches and revealed that a subset entered the brain during later development. Together, these analyses provide a stage-resolved resource for investigating brain pericyte maturation, heterogeneity, and spatial dynamics.

## Materials and Methods

### Zebrafish husbandry and preparation

Adult zebrafish were maintained in an automated fish housing system (ESEN, Beijing, China) at a temperature of 28°C, with a 14-hour light/10-hour dark cycle. The embryos and larvae were kept in an incubator under the same temperature and light/dark cycle. Methylene blue was added to the Hank’s solution until 2 dpf. All zebrafish handling procedures were approved by the Center of Excellence in Brain Science and Intelligence Technology, Chinese Academy of Sciences (Protocol number NA-046-2019, renewed version NA-046-2023).

Zebrafish at 3, 6, 15, 50, 100, and 200 dpf were used for scRNA-seq, whereas zebrafish at 6.5, 10, 11–30, 50, 100, and 200 dpf were used for imaging experiments, as indicated in the Figure legends. Sex was not considered as a biological variable for embryos, larvae, and juveniles because sex cannot be reliably determined at these stages. For juveniles at 50 dpf, sex determination was also difficult, so fish were randomly selected for scRNA-seq and imaging. For adults, four males and four females were used for each scRNA-seq sample, and imaging was performed on male fish because the available imaged adult samples were male.

### Zebrafish lines

The following lines were used: Ki(pdgfrb-P2A-GAL4-VP16)*^ion33d^* abbreviated as Ki(pdgfrb:GAL4-VP16) [45], Tg(4xnrUAS:GFP)*^c369^* abbreviated as *Tg(4xnrUAS:GFP)* [56], *Tg(fli1ep:DsRedEx)^um13^* abbreviated as *Tg(fli1a:DsRedEx*) [57], *Tg(5xUAS:EGFP)^nkuasgfp1a^* abbreviated as *Tg(5xUAS:EGFP)* [58], *Tg(kdrl:TagBFP)^ion69d^* abbreviated as *Tg(kdrl:TagBFP)*, *Ki(ndufa4l2a-P2A-GAL4FF)^ion213d^* abbreviated as *Ki(ndufa4l2a-GFF)*, *Ki(ndufa4l2a:tetoff-NTR-mCherry)^ion293d^* abbreviated as *Ki(ndufa4l2a:tetoff-NTR-mCherry)*, and *Ki(frzb:GAL4FF-P2A-GAL4-VP16)^ion292d^* abbreviated as *Ki(frzb-GFF)*.

### Cell dissociation and flow cytometry

A total of 100 *Ki(pdgfrb:GAL4-VP16);Tg(4xnrUAS:GFP)* zebrafish larvae at each developmental stage (3, 6, or 15 dpf) were anesthetized with 0.02% tricaine and transferred to pre-chilled DMEM/F12 medium. Brains were rapidly dissected on ice using fine forceps in batches of 5–10 larvae to preserve tissue integrity. For later stages, 50 juvenile zebrafish (50 dpf), 8 adult zebrafish (100 dpf), and 8 adult zebrafish (200 dpf) were euthanized, decapitated, and their brains were dissected immediately on ice.

Dissected brains were enzymatically dissociated in digestion solution (DMEM/F12 medium containing 28 units/mL papain, 0.02 mg/mL DNase, and 0.48 mg/mL L-cysteine), and purified by washing solution (DPBS containing 5 mM HEPES, 5% FBS, and 0.29% D-glucose) following a previously reported protocol [59]. Single-cell suspensions were obtained by gentle trituration and filtration. EGFP-positive cells were isolated using FACS on a MoFlo Astrios EQ (Beckman Coulter). To retain a small fraction of GFP-low and GFP-negative cells for cell-type annotation and comparison, a permissive GFP gate was applied relative to non-transgenic controls. Following sorting, cells were centrifuged at 300 × g and resuspended in DPBS (Gibco, Thermo Fisher Scientific) at ∼700 cells/μL. Approximately 25,000 cells per sample were used for single-cell library preparation.

### Droplet-based single-cell cDNA library preparation and sequencing

Single-cell suspensions and barcode-labeled Gel Beads were encapsulated into nanoliter-scale droplets using the Chromium Single Cell 3’ platform (10x Genomics). Within each Gel bead-in-emulsion (GEM), cells were lysed and mRNAs were captured by barcoded oligonucleotides, followed by reverse transcription to generate barcoded cDNA.

After reverse transcription in GEMs, barcoded cDNA was recovered, amplified, and used for library construction according to the manufacturer’s protocol (10x Genomics). Libraries were indexed for multiplexing and quality-checked using a Qubit 3.0 Fluorometer (Thermo Fisher Scientific) and an Agilent 2100 Bioanalyzer (Agilent Technologies). Paired-end sequencing was performed on an Illumina NextSeq 2000 platform.

### Quality control and preprocessing

Raw sequencing data were processed using Cell Ranger (version 3.1.0, 10x Genomics) with default parameters, which performs read alignment using the STAR aligner against the *Danio rerio* reference genome (GRCz11). Gene–cell count matrices were generated for downstream analyses. Further analyses were performed in R (version 3.6.1) using the Seurat R package (version 3.1.2). Low-quality cells were removed based on the following criteria: <500 UMIs, <200 detected genes, or >15% mitochondrial gene content. Empty droplets were removed during Cell Ranger cell calling and subsequent Seurat filtering. Doublets were identified using DoubletFinder (v2.0.2) and excluded prior to downstream analysis.

### Seurat data integration

Datasets across different developmental stages were integrated using Seurat’s canonical correlation analysis (CCA) workflow (Seurat version 3.1.2). Highly variable features were identified using FindVariableFeatures and integration features were selected using FindIntegrationFeatures. Integration anchors were identified using FindIntegrationAnchors, and datasets were merged using IntegrateData to correct for batch effects while preserving biological variation.

The integrated expression matrix was scaled using ScaleData, followed by principal component analysis (PCA). The first 30 principal components were used to construct a shared nearest-neighbor (SNN) graph with FindNeighbors (dims = 1:30). Cell clustering was performed using FindClusters (resolution = 0.4). Two-dimensional visualization was generated using RunTSNE (dims = 1:30). The integrated dataset was used for clustering, visualization, and cell-type annotation. Differential expression, pathway enrichment, pseudotime analysis, and CellChat analysis were performed using the normalized RNA assay or raw count matrices, as appropriate.

### Differentially expressed genes (DEGs) analysis

DEGs were identified using Seurat’s FindMarkers function with a Wilcoxon rank-sum test. P values were adjusted using the Bonferroni correction. Genes with an absolute log2 fold change > 0.25 and adjusted P < 0.05 were considered significant unless otherwise specified.

### Gene Ontology (GO) biological process and Kyoto Encyclopedia of Genes and Genomes (KEGG) pathway enrichment analyses

Gene Ontology (GO) and Kyoto Encyclopedia of Genes and Genomes (KEGG) enrichment analyses were performed using the clusterProfiler R package (v3.18.1). Zebrafish (Danio rerio) functional annotations were generated by aligning protein sequences against curated GO- and KEGG-associated animal protein databases using DIAMOND (v0.9.7). Homologous proteins were identified with an E-value cutoff of <1 × 10⁻, and the highest-scoring homolog for each query was retained for functional annotation. The resulting GO and KEGG annotation tables were converted into custom TERM2GENE mappings and used for downstream enrichment analysis with the clusterProfiler::enricher function. Multiple testing correction was performed using the Benjamini–Hochberg method, and terms with an adjusted P value < 0.05 were considered significantly enriched. Enrichment results were visualized using ggplot2 (v3.2.1).

### Cell–cell communication analysis

Cell–cell communication was inferred using CellChat (version 2.1.2). Zebrafish genes were converted to their mammalian orthologs based on Ensembl orthology annotations. Only genes with unambiguous ortholog mapping were retained for CellChat analysis. The human CellChatDB was used after zebrafish-to-human ortholog conversion. A CellChat object was constructed from the normalized expression matrix, and ligand–receptor interactions were inferred using the standard CellChat workflow. Communication probabilities were computed using default parameters. For comparison across cell types and developmental stages, interaction networks were summarized using the aggregateNet function. Analyses were performed among pericytes (PC), endothelial cells (EC), neurons (Neu), and radial glia (RG). For the 15 dpf stage, ECs were excluded due to insufficient cell recovery. Because cell numbers differed across stages, CellChat results were interpreted as inferred relative communication patterns.

### Pseudotime trajectory analysis

Developmental trajectories of brain pericytes were inferred using the Monocle2 R package (version 2.9.0) in R (version 3.6.1). Raw count matrices generated from Seurat were imported into Monocle2 and converted into a CellDataSet object. The root state was manually assigned to the state enriched for early larval pericytes, representing the earliest developmental stage, and was used as the starting point for pseudotime ordering. Ordering genes were identified using the differentialGeneTest function with a q-value cutoff of <0.01. Genes associated with developmental progression were selected by comparing a full model incorporating developmental stage as a variable (full model: expression ∼ stage) with a reduced/null model lacking stage effects. Dimensionality reduction and trajectory inference were performed using the DDRTree algorithm implemented in the reduceDimension function with default parameters. Cells were subsequently ordered along the reconstructed trajectory using the orderCells function to calculate pseudotime values and visualize the developmental progression of brain pericytes from larval to adult stages.

### Genomic DNA purification and genotyping

Genomic DNA was extracted from frozen larvae or adult tail-fin samples using a lysis solution containing 10 mM Tris-HCl, 10 mM EDTA, 200 mM NaCl, 0.05% SDS, and 0.4 mg/mL proteinase K. Samples were incubated at 55°C for 4 h. After incubation, the lysate was precipitated with 70% ethanol, dried for 10 minutes in a 60°C metal bath, and then resuspended in distilled water (ddH_2_O). The DNA concentration was adjusted to 10–100 ng/μL with ddH_2_O. PCR amplification was performed using the 2x EsTaq Master Mix kit (CWBIO) and appropriate primers. PCR products were analyzed by agarose gel electrophoresis and Sanger sequencing.

### Generation of knock-in lines

The *Ki(ndufa4l2a:GAL4FF)^ion213d^, Ki(ndufa4l2a:tetoff-NTR-mCherry)^ion293d^,* and *Ki(frzb:GAL4FF-P2A-GAL4-VP16)^ion292d^* lines used in this work were generated by CRISPR/Cas9-mediated knock-in technology as previously reported [55, 60]. The optimal sgRNA target was selected through a mutation efficiency test for the sgRNA candidates. The *ndufa4l2a-P2A-GAL4FF* donor plasmid was constructed by sequentially replacing the left and right arms of *pdgfrb-P2A-GAL4-VP16* donor with the corresponding *ndufa4l2a* homology arms [55]. Then, the *GAL4-VP16* in the donor was replaced by *GAL4FF*. The *ndufa4l2a-P2A-tetoff-NTR-mCherry* donor plasmid was constructed by sequentially replacing the *GAL4FF* with *tetoff-NTR-mCherry* in the *ndufa4l2a-P2A-GAL4FF* donor plasmid. The *frzb-P2A-GAL4FF-P2A-GAL4-VP16* donor plasmid was generated by replacing the *pdgfrb* homology arms with the corresponding *frzb* homology arms and inserting *GAL4FF-P2A* immediately upstream of *GAL4-VP16*.

To generate the *Ki(ndufa4l2a:GAL4FF)^ion213d^* line, 600 pg Cas9 nuclease, 100 pg *ndufa4l2a* KI sgRNA and 25 pg donor plasmid were mixed and injected into the one-cell-stage *Tg(4xnrUAS:GFP)* embryos. Larvae displaying GFP fluorescence after 5 dpf were selected and raised to adulthood. To generate the *Ki(ndufa4l2a:tetoff-NTR-mCherry)^ion293d^* line, 600 pg Cas9 nuclease, 100 pg *ndufa4l2a* KI sgRNA and 25 pg donor plasmid were mixed and injected into the one-cell-stage *mitfa^w2/w2^ (nacre*) embryos. Larvae displaying mCherry fluorescence after 5 dpf were selected and raised to adulthood. To generate the *Ki(frzb:GAL4FF-P2A-GAL4-VP16)^ion292d^* line, 600 pg Cas9 nuclease, 100 pg *frzb* KI sgRNA and 15 pg donor plasmid were mixed and injected into the one-cell-stage *Tg(4xnrUAS:GFP)* embryos. Larvae displaying GFP fluorescence after 3 dpf were selected and raised to adulthood. The F0 adults were outcrossed to identify germline-transmitting founders, and fluorescence-positive F1 embryos/larvae were raised to establish stable lines. The correct insertion of the donor plasmid into the genome was confirmed by PCR and sequencing.

### Generation of transgenic line

The *Tg(kdrl:TagBFP)^ion69d^* line was generated by using Tol2-mediated transgenesis [61]. The TagBFP fragment was cloned into the *Tol2-kdrl* backbone to generate the *Tol2-kdrl:TagBFP* construct. 25 pg *Tol2-kdrl:TagBFP* construct and 25 pg Tol2 transposase mRNA were mixed and injected to one-cell stage embryos. Fluorescent larvae were selected and raised to adulthood. Adult fish were outcrossed to screen founders with germline transmission.

### *In vivo* imaging of zebrafish

*In vivo* fluorescent images of the zebrafish larvae were captured at room temperature using the FV3000 (Olympus) confocal fluorescence microscope. Live embryos were immobilized in 1.5% low-melting agarose containing 0.02% MS-222 in 35 mm glass bottom petri dishes (MatTek). Images were acquired with a z-step of 5 μm at 1024 × 1024 pixels. ImageJ and Imaris were used to analyze the imaging data.

### Imaging of adult zebrafish brains

For imaging of the juvenile and adult zebrafish brains, we employed the CUBIC brain clearing method as previously reported [45, 62]. Briefly, the brains were dissected and fixed with 4% paraformaldehyde (PFA) at 4°C for 12 hours and subsequently washed with cold phosphate-buffered saline (PBS) for an additional 12 hours at 4°C. Following the PBS wash, CUBIC-R1 (25% Urea, 25% Quadrol, and 15% Triton X-100) treatment was carried out at 37°C for 24 hours. Then, the cleared brains were embedded in 2.0% low-melting agarose and imaged using the same confocal microscope described above, with acquisition settings adjusted for cleared brain samples. ImageJ and Imaris were used for image processing, three-dimensional reconstruction, and quantification where applicable.

### Quantification and statistical analysis

Statistical procedures for differential expression and pathway enrichment analyses are described in the corresponding Method details. No additional inferential statistical tests were applied to the imaging-based descriptive analyses unless otherwise indicated. Quantifications are presented as cell counts, proportions, or inferred interaction strengths, as described in the Figure legends.

## Results

### scRNA-seq of zebrafish brain pericytes spanning larval to adult stages

To obtain the transcriptional profiles of brain pericytes across development, we performed scRNA-seq on zebrafish brain pericytes at 3, 6, 15, 50, 100, and 200 days post-fertilization (dpf), covering the early larval stage (3 and 6 dpf), late larval stage (15 dpf), juvenile stage (50 dpf), and adult stage (100 and 200 dpf). Among them, the 3- and 6-dpf datasets, which were generated in our previous studies (GSA: CRA018308 and CRA030225), were included in the present study [25, 47]. To extend the developmental series, we further performed scRNA-seq at 15, 50, 100, and 200 dpf (Fig. S1A).

Brains from the reporter line *Ki(pdgfrb:GAL4-VP16);Tg(4xnrUAS:GFP)* [45], in which pericytes express green fluorescent protein (GFP), were dissected and dissociated into single-cell suspensions following our previously established protocol (Fig. S1A) [25, 47]. Pericytes were enriched by fluorescence-activated cell sorting (FACS) and subsequently processed using the 10x Genomics Chromium workflow (Fig. S1A).

After quality control and filtering, 34,853 brain cells were retained for analysis and visualized on a t-SNE map (Fig. S1B). Based on the expression of previously reported pericyte markers, including *pdgfrb*, *abcc9*, and *ndufa4l2a* [40, 50, 53], we identified three mural cell clusters comprising pericytes and a minor smooth muscle cell (SMC) population (Fig. S1B–D). Other major brain cell populations were annotated based on respective canonical marker gene expression (Fig. S1E) [47]. We also identified candidate pericyte-enriched genes, including *angptl3*, *rasl12*, *kazald3*, *eva1bb*, and *sh3d21* (Fig. S1E).

Among these markers, *ndufa4l2a*, which encodes a hypoxia-responsive mitochondrial protein that modulates Complex I activity [63], exhibited particularly high expression and specificity in brain pericytes (Fig. S1D,E), making it a strong candidate for targeted labeling of pericytes. A transgenic line utilizing the *ndufa4l2a* promoter was previously developed to label pericytes [53]. To further enhance the specificity of brain pericyte labeling, we generated a *Ki(ndufa4l2a-GFF)* line using CRISPR/Cas9-mediated knock-in technology [55, 60]. In this knock-in line, *ndufa4l2a*+ cells were specifically localized to the brain and associated with blood vessels, with minimal labeling in the trunk, confirming the utility of this marker for brain-specific pericyte labeling (Fig. S1F-H, Video S1).

We then examined the spatiotemporal heterogeneity of the captured pericytes. Dimensionality reduction and t-SNE visualization of the scRNA-seq datasets showed that pericytes at the adult stage (100 and 200 dpf) shared comparable transcriptional profiles with those at the juvenile stage (50 dpf), but were markedly different from those at the larval stage (3, 6, and 15 dpf) (Fig. 1A). Moreover, pericytes at the late larval stage (15 dpf) also showed transcriptional differences compared to the early larval stages (Fig. 1A). To further characterize their transcriptional changes during development, we identified a set of differentially expressed genes (DEGs) specific to pericytes at different stages (Fig. 1B–D). Genes such as *fosl2* and *rgcc* were highly expressed in larval pericytes, whereas *b2m* and *clu* were more highly expressed in adult pericytes (Fig. 1C,D). Meanwhile, genes such as *adgre10* and *rgs5a* were preferentially expressed at intermediate stages (Fig. 1C,D). These results suggest progressive transcriptional changes of brain pericytes during development.

**Fig. 1.**
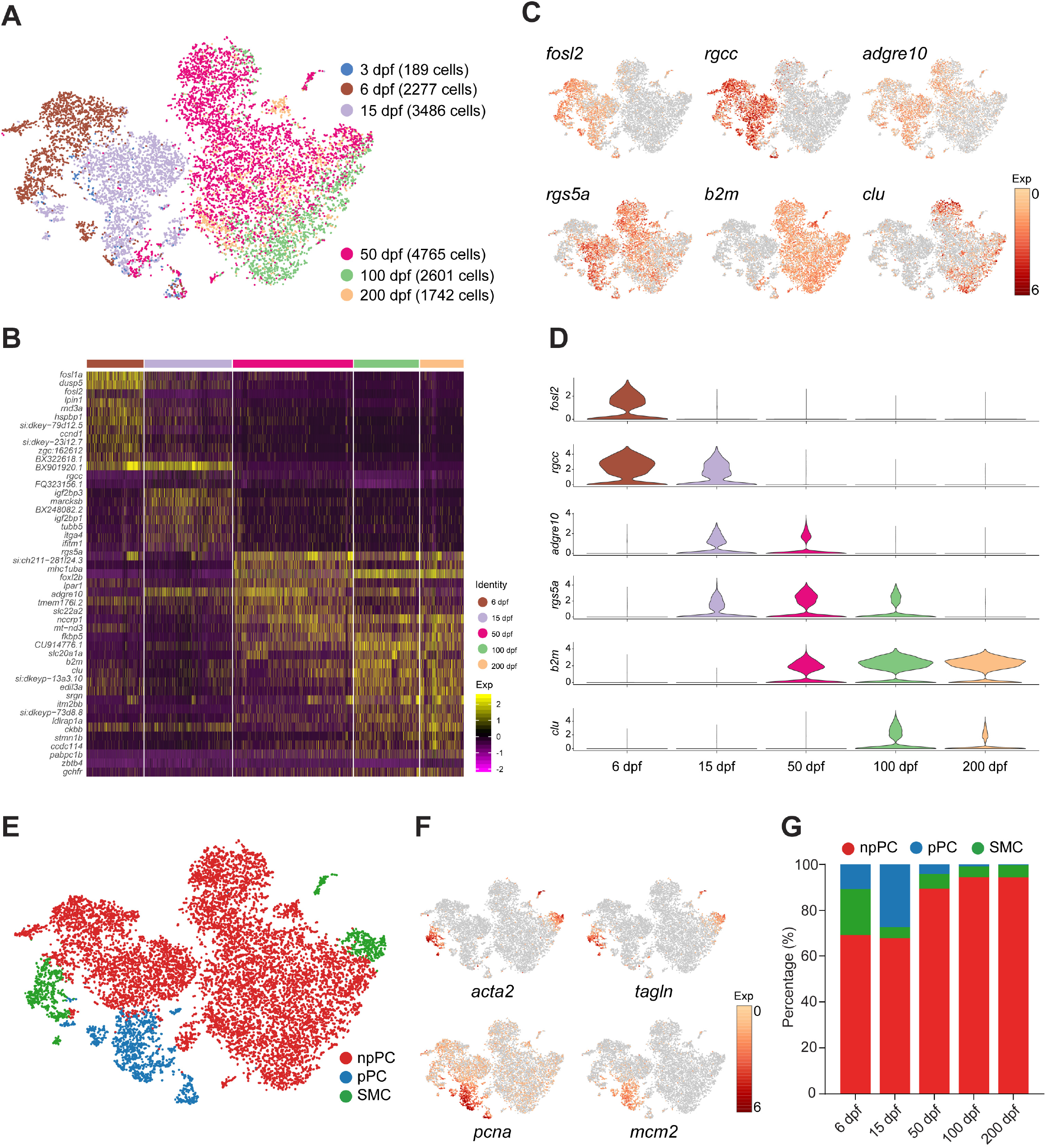
scRNA-seq of zebrafish brain pericytes spanning larval to adult stages. (A) t-SNE plot displaying brain mural cells, including pericytes and SMCs, from *Ki(pdgfrb:GAL4-VP16);Tg(4xnrUAS:GFP)* zebrafish at 3, 6, 15, 50, 100, and 200 dpf. Cells from different developmental stages are color-coded. (B) Heatmap showing top DEGs in the brain pericytes of different developmental stages. (C) t-SNE plots showing expression levels of larval feature genes *fosl2* and *rgcc*, larval and juvenile common feature genes *adgre10* and *rgs5a*, as well as the adult feature genes *b2m* and *clu*, in brain pericytes. (D) Violin plots show the dynamic expression of stage-specific genes presented in (C) during development. (E) t-SNE plot displaying different types of brain pericytes at all stages. SMCs in green, proliferating pericytes (pPC) in blue, non-proliferating pericytes (npPC) in red. (F) t-SNE plots showing expression levels of the SMC markers *acta2* and *tagln* and the proliferation markers *pcna* and *mcm2*. (G) Proportion of non-proliferating pericytes, proliferating pericytes, and SMCs in zebrafish brain of different developmental stages. The 3-dpf stage was excluded from this proportion analysis because of the small number of recovered pericytes. Non-proliferating pericytes in red, proliferating pericytes in blue, and SMCs in green.

Within the mural-cell compartment, we distinguished 12,381 non-proliferating pericytes, 1,502 proliferating pericytes, and 1,177 SMCs based on the proliferation marker genes (*pcna*, *mcm2*) and SMC marker genes (*acta2*, *tagln*) (Fig. 1E,F). The proportion of non-proliferating pericytes showed a gradual increase across development, whereas that of proliferating pericytes progressively decreased after the late larval stage (Fig. 1G). Notably, SMCs emerged at the early larval stage and persisted thereafter. Because the number of 3-dpf pericytes was relatively small, we excluded this stage from the proportion analysis to improve robustness.

Thus, we established time-series scRNA-seq datasets of pericytes spanning the larval, juvenile, and adult stages.

### Age-dependent transcriptional changes of pericytes across development

We then systematically analyzed transcriptional changes in brain pericytes across development. Following developmental progression, we performed trajectory analysis on all pericytes from different stages using the Monocle2 algorithm. This pseudotime analysis was used to order stage-resolved transcriptional states and was not interpreted as direct lineage tracing. This analysis revealed a continuous, dynamic transition in gene expression from larval to adult brain pericytes (Fig. 2A and S2A). We further identified three major gene expression modules with distinct transcriptional signatures along the trajectory: module 1, corresponding to early developmental states and enriched for protein synthesis; module 2, corresponding to intermediate states and enriched for cell–cell signaling; and module 3, corresponding to adult states and enriched for metabolic activity (Fig. 2B,C). Examination of module-specific gene expression across development demonstrated a progressive decrease in genes related to protein synthesis and cell–cell signaling, accompanied by a concomitant increase in genes associated with energy metabolism from larval to adult stages (Fig. 2D). Collectively, these results reveal progressive shifts in transcriptional programs of brain pericytes during development.

**Fig. 2.**
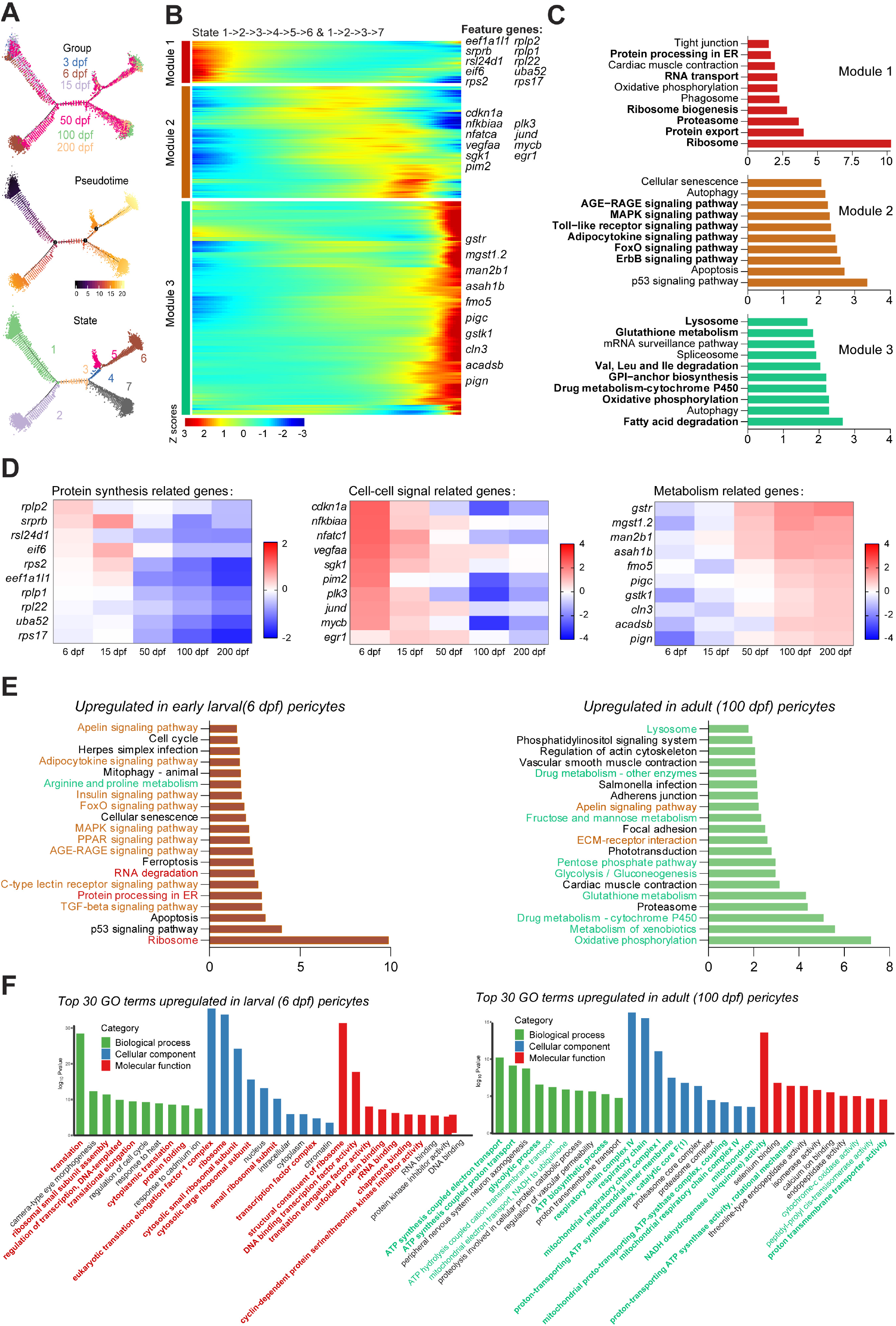
Age-dependent transcriptional dynamics of brain pericytes across development. (A) Pseudotime analysis of brain pericytes based on developmental stages. Cell trajectory maps display developmental stages, pseudotime progression, and pseudotime states. (B) Dynamic molecular changes along the pseudotime trajectory. Left: heatmap showing gene expression patterns across modules; right: representative genes enriched in each module. (C) KEGG analysis of module-associated genes in the three expression modules along the pseudotime trajectory. Pathways related to protein synthesis (module 1), cell–cell signaling (module 2), and metabolic activity (module 3) are highlighted in bold. (D) Heatmap showing the expression levels of genes associated with protein synthesis, cell–cell signaling, and metabolism in brain pericytes across different developmental stages. (E) KEGG analysis of DEGs in larval (6 dpf) and adult (100 dpf) brain pericytes. Pathways related to protein synthesis are shown in red, cell–cell signaling pathways in brown, and metabolic pathways in green. (F) GO analysis of DEGs in larval (6 dpf) and adult (100 dpf) brain pericytes. GO terms related to protein synthesis in larval pericytes are shown in red, and those related to metabolic activity in adult pericytes are shown in green.

To further support the trajectory analysis, we next performed KEGG pathway enrichment analyses on 6-dpf and 100-dpf brain pericytes. This revealed that larval pericytes were enriched for pathways related to protein synthesis and cell–cell signaling, while adult pericytes were associated with pathways mainly involved in metabolic activity (Fig. 2E). In addition, pericytes at the late larval (15 dpf) and juvenile (50 dpf) stages also showed greater enrichment of protein synthesis- and cell–cell signaling-related pathways, together with lower metabolic activity, compared with adult (100 dpf) brain pericytes (Fig. S2B,C). Gene Ontology (GO) term analysis further supported elevated energy metabolism in adult pericytes, while also reflecting the high protein synthesis demand in larval pericytes (Fig. 2F). Because of the small number of recovered 3-dpf pericytes, this stage was excluded from the pairwise KEGG and GO enrichment analyses but retained in the pseudotime analysis.

Collectively, these results highlight the age-dependent transcriptional signatures of brain pericytes and suggest that larval pericytes are primed for intercellular communication and growth, while mature pericytes adopt a more metabolically specialized state consistent with a maintenance-oriented phenotype.

### Progressively reduced inferred cell–cell communication of pericytes across development

The transcriptional shift away from cell–cell signaling in adult pericytes suggested developmental changes in their intercellular crosstalk. To investigate this, we employed CellChat to analyze cell–cell interactions among pericytes, ECs, radial glial cells (RGs), and neurons across developmental stages, grouped into early larval (3 and 6 dpf), late larval (15 dpf), juvenile (50 dpf), and adult (100 and 200 dpf) stages.

Our analysis revealed that, during the early larval stage, brain pericytes engage in robust intercellular communication, particularly with ECs and RGs (Fig. 3A and S3A). Given their strategic anatomical localization between the vascular endothelium and neural compartments, pericytes are structurally positioned to interact with both ECs and RGs. While pericyte–EC communication has been extensively studied, the functional significance of pericyte–RG interactions remains comparatively underexplored. The number of pericyte-involved interactions was markedly lower at juvenile and adult stages than at the early larval stage (Fig. S3B), whereas total interaction strength progressively declined during development (Fig. 3B), with a marked reduction in signaling interactions from pericytes to ECs and RGs (Fig. 3C and S3C–E). These inferred interactions raise the possibility that RGs may contribute to a transient developmental neurovascular niche for pericyte maturation or specialization. Consistently, the overall interaction strength also showed a gradual decrease from larval to adult stages (Fig. S3F).

**Fig. 3.**
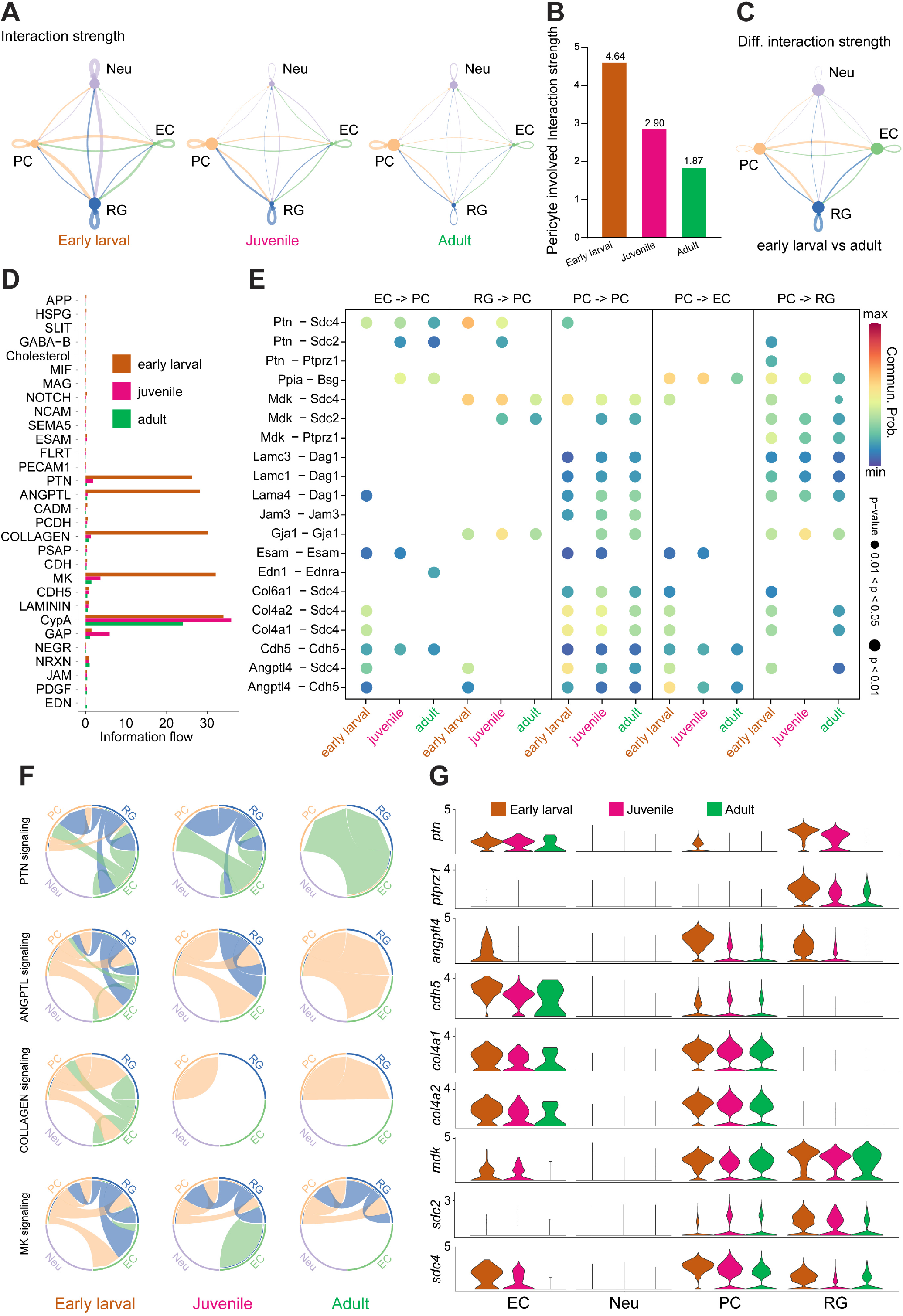
Brain pericytes exhibit progressively reduced inferred cell–cell communication across development. (A) Cell–cell communication network diagrams showing interaction strength among pericytes (PC), ECs, neurons (Neu), and radial glial cells (RG) in early larval (3 and 6 dpf), juvenile (50 dpf), and adult (100 and 200 dpf) brains. (B) Bar plot quantifying total inferred pericyte-associated interaction strength across developmental stages. (C) Cell–cell communication network diagram showing the distribution of differential interaction strengths between early larval and adult brain cells. (D) Bar chart showing the information flow of key signaling pathways in early larval, juvenile, and adult brain pericytes. (E) Dot plots showing enriched ligand–receptor interactions between pericytes and other brain cell types in early larval, juvenile, and adult zebrafish. (F) Chord diagrams illustrating the interaction strengths of the PTN, ANGPTL, COLLAGEN, MK, and CypA signaling pathways between pericytes and other brain cell types at different developmental stages. (G) Violin plots showing the expression of genes involved in cell–cell communication during development, including PTN signaling (*ptn*, *ptprz1*, *sdc2*, *sdc4*), ANGPTL signaling (*angptl4*, *cdh5*, *sdc2*, *sdc4*), COLLAGEN signaling (*col4a1*, *col4a2*, *sdc4*), MK signaling (*mdk*, *sdc2*, *sdc4*), and CypA signaling (*ppia*, *bsg*).

Detailed analysis identified five prominent inferred signaling pathways involved in pericyte-associated communications: PTN, ANGPTL, collagen, MK, and CypA signaling (Fig. 3D). PTN, ANGPTL, collagen, and MK signaling pathways exhibited a progressive decline in activity during development (Fig. 3D–F), accompanied by reduced expression of associated genes, including *ptn*, *ptprz1*, *angptl4*, *cdh5*, *col4a1*, *col4a2*, *mdk*, *sdc2*, *and sdc4* (Fig. 3G). By contrast, CypA signaling showed a weaker and less stage-dependent change. Although ECs were absent from the late larval dataset, we performed CellChat analysis among pericytes, RGs, and neurons at this stage (Fig. S3G). Consistent with the overall trend, interactions between pericytes and RGs progressively decreased from early larval to adult stages (Fig. S3H,I), whereas the overall interaction strength within the pericyte population showed a slight increase at the late larval stage but remained relatively stable across development (Fig. S3J).

Together, these results reveal a developmental trajectory of brain pericytes characterized by progressively diminished extrinsic communication, particularly with RGs and ECs. These analyses support a model in which brain pericytes transition from a highly interactive, niche-engaged state during early development to a more metabolically active state with reduced inferred extrinsic signaling interactions in adulthood, reflecting progressive transcriptional reprogramming during maturation.

### Identification of a pericyte subpopulation with early-stage- and fibroblast-like transcriptional profiles and high *frzb* expression

We next examined the substantial heterogeneity of non-proliferating brain pericytes across developmental stages and identified distinct clusters with stage-specific differences in cellular composition (Fig. S4A,B). Notably, a distinct brain pericyte subpopulation was detected in datasets from both larval and juvenile/adult stages (Fig. 4A), characterized by elevated expression of feature genes including *frzb*, *col1a1a*, *col1a2*, and *moxd1* (Fig. 4B and S4C). We designated these cells as Type-B pericytes, whereas the remaining brain pericytes were classified as Type-A pericytes (Fig. 4A). The proportion of Type-B pericytes increased from 6 to 15 dpf and gradually declined thereafter (Fig. 4C), consistent with a potential association with developmental expansion. Independent analyses of early larval (6 dpf), late larval (15 dpf) and adult (100 dpf) datasets confirmed the presence of Type-B clusters at each stage (Fig. S4D–L).

**Fig. 4.**
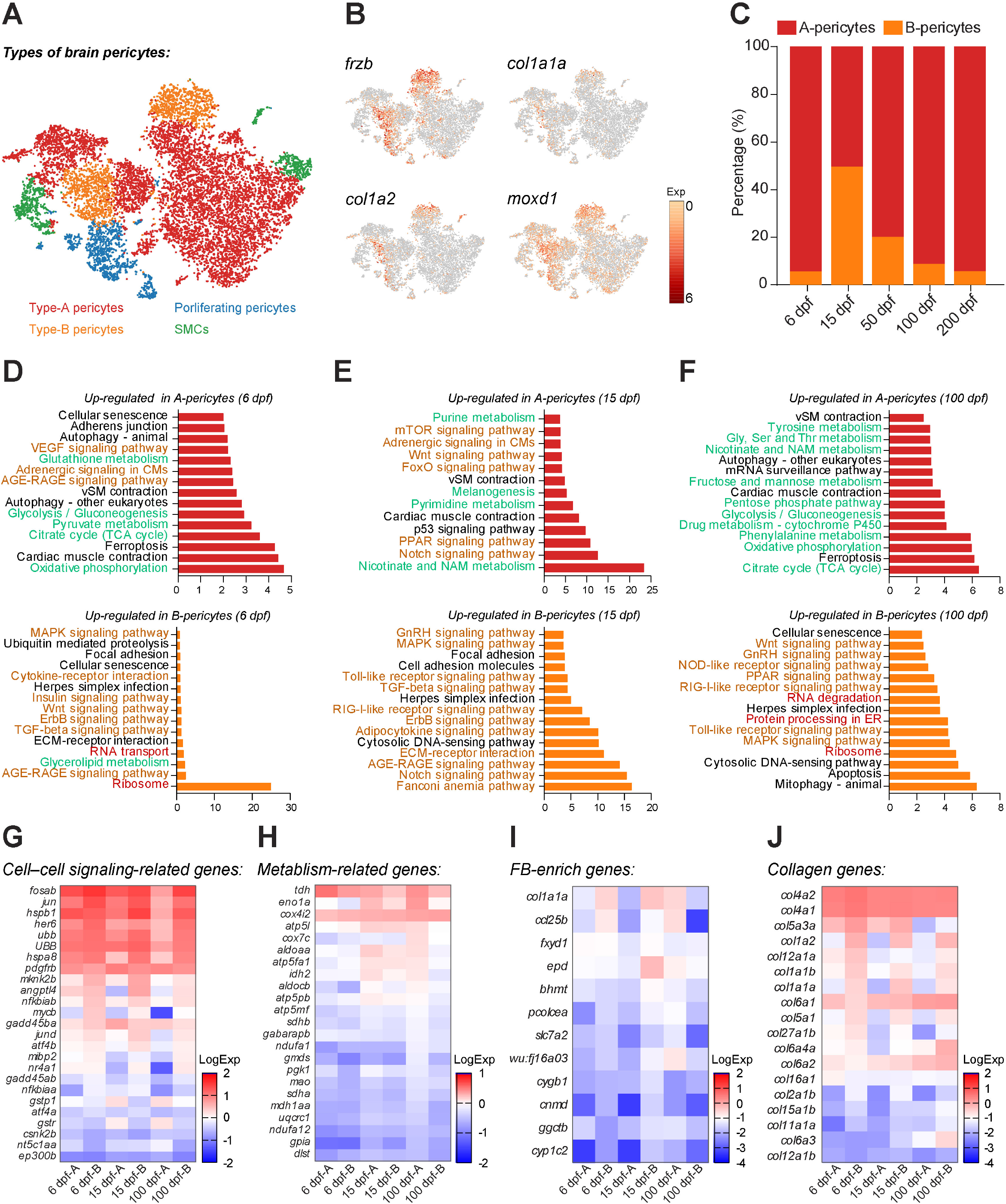
Identification of Type-B pericytes characterized by an early-stage- and fibroblast-like transcriptional signature and elevated *frzb* expression. (A) t-SNE plot displaying SMCs and different types of pericytes of the *Ki(pdgfrb:GAL4-VP16);Tg(4xnrUAS:GFP)* zebrafish brain at all stages. Type-A pericytes are shown in red, Type-B pericytes in orange, proliferating pericytes in blue, and SMCs in green. (B) t-SNE plots showing expression levels of Type-B pericyte marker genes *frzb*, *col1a1a, col1a2*, and *moxd1*. (C) Proportions of Type-A and Type-B pericytes in the zebrafish brain at different developmental stages. Type-A pericytes are shown in red and Type-B pericytes in orange. (D) KEGG pathway analysis of DEGs from Type-A and Type-B pericytes in the early larval (6 dpf) zebrafish brain. Protein synthesis-related pathways are shown in red, cell–cell signaling pathways in brown, and metabolism-related pathways in green. (E) KEGG pathway analysis of DEGs from Type-A and Type-B pericytes in the late larval (15 dpf) zebrafish brain. Cell–cell signaling pathways are shown in brown, and metabolism-related pathways in green. (F) KEGG analysis for the DEGs from Type-A pericytes and Type-B pericytes in the adult (100 dpf) zebrafish brain. Protein synthesis-related pathways are shown in red, cell–cell signaling pathways in brown, and metabolism-related pathways in green. (G) Heatmap showing the expression levels of cell–cell signaling-related genes in Type-A and Type-B brain pericytes across developmental stages. (H) Heatmap showing the expression levels of metabolism-related genes in Type-A and Type-B brain pericytes across developmental stages. (I) Heatmap showing the expression levels of fibroblast-enriched genes in Type-A and Type-B brain pericytes across developmental stages. (J) Heatmap showing the expression levels of collagen genes in Type-A and Type-B brain pericytes across developmental stages.

To define the molecular features of Type-B pericytes, we performed KEGG pathway analysis comparing Type-A and Type-B pericytes at early larval, late larval, and adult stages. Relative to stage-matched Type-A pericytes, Type-B pericytes were preferentially enriched for pathways associated with cell–cell communication and protein synthesis, whereas Type-A pericytes preferentially expressed genes linked to metabolic and adult-associated pathways (Fig. 4D–F). Differential expression patterns of genes related to cell–cell signaling and metabolic activity across development further supported the distinct transcriptional identities of these two populations (Fig. 4G,H). These findings indicate that Type-B pericytes retain a comparatively early-stage-like transcriptional profile within the same brain microenvironment. In addition, Type-B pericytes exhibited elevated expression of fibroblast-enriched and collagen-associated genes, consistent with a fibroblast-like state (Fig. 4I,J). Despite their fibroblast-like gene expression, Type-B cells retained pericyte identity and were validated by perivascular localization and co-labeling with the *ndufa4l2a* reporter *in vivo* (Fig. 5B).

**Fig. 5.**
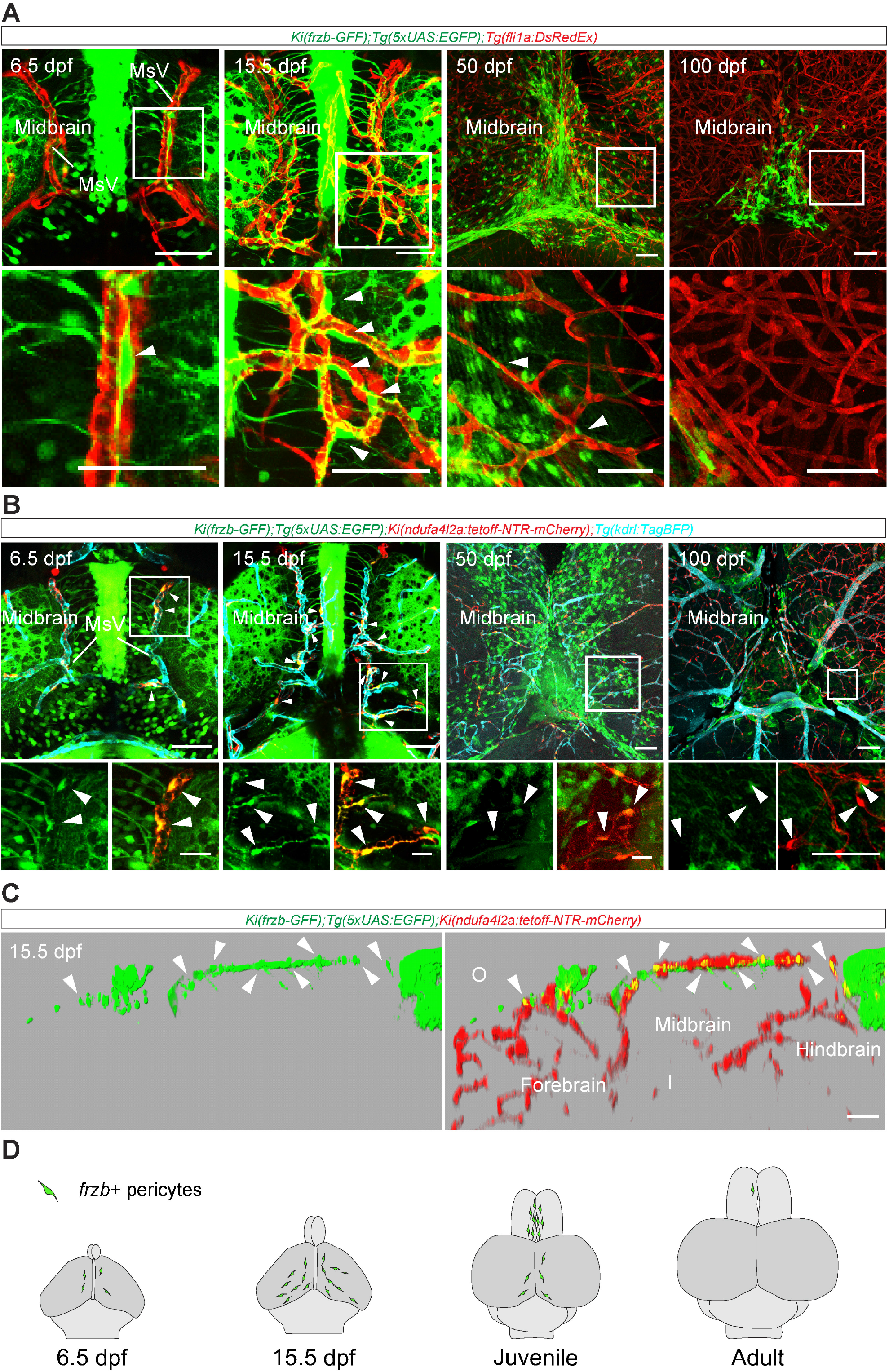
Time course and spatial distribution of *frzb*+ pericytes across development. (A) Representative images of *frzb*+ pericytes and blood vessels on the dorsomedial surface of the midbrain in *Ki(frzb-GFF);Tg(5xUAS:EGFP);Tg(fli1a:DsRedEx)* zebrafish at 6.5, 15.5, 50, and 100 dpf. ECs in red, *frzb*+ cells in green. Perivascular EGFP+ cells with pericyte-like morphology were identified as *frzb*+ pericytes. See also Videos S2–S4. (B) Representative images of *frzb*+ pericytes and blood vessels on the dorsomedial surface of the midbrain of *Ki(frzb-GFF);Tg(5xUAS:EGFP);Ki(ndufa4l2a:tetoff-NTR-mCherry);Tg(kdrl:TagBFP)* zebrafish at 6.5, 15.5, 50, and 100 dpf. ECs in cyan, *frzb*+ cells in green, pericytes in red. (C) Three-dimensional reconstruction showing the dorsomedial localization of *frzb*+ pericytes in the midbrain and forebrain at 15.5 dpf in *Ki(frzb-GFF);Tg(5xUAS:EGFP);Ki(ndufa4l2a:tetoff-NTR-mCherry);Tg(kdrl:TagBFP)* larvae. Images were reconstructed and analyzed using Imaris (version 9.0.1, Bitplane). Volumetric rendering was performed in Normal Shading mode. The view was manually oriented to a lateral perspective, and the Clipping tool was used to isolate regions of interest. O, outside the brain; I, inside the brain. (D) Schematic model illustrating the spatiotemporal distribution of *frzb*+ pericytes in the zebrafish brain during development. This schematic is intended to provide a qualitative summary of the observed distribution patterns. Images are shown in dorsal view as partial z-projections in (A) and (B), and in sagittal-section view in (C). Scale bars, 50 μm in (A–C).

Together, these findings identify a transcriptionally distinct brain pericyte subpopulation with high *frzb* expression that exhibits both an early-stage-like transcriptional state and fibroblast-like transcriptional features.

### *In vivo* mapping of a transient *frzb*+ pericyte population

To investigate the *in vivo* dynamics of Type-B pericytes, we focused on the marker gene *frzb*, which is highly expressed in Type-B pericytes from 6 dpf onward (Fig. S4C). We generated a *Ki(frzb:GAL4FF-P2A-GAL4-VP16)* knock-in line, hereafter referred to as *Ki(frzb-GFF)*, using CRISPR/Cas9-mediated knock-in (Fig. S5A; Video S2) [55, 60], enabling longitudinal tracking of *frzb*-enriched Type-B pericytes during development.

In the brain of the *frzb* reporter line, although neurons in the cerebellum and neuropil in the midbrain were broadly labeled (Fig. S5A), pericytes could still be readily identified based on their perivascular localization and characteristic morphology (Fig. 5A; Videos S3 and S4). The identity of these cells as pericytes was further confirmed using a pericyte reporter background (Fig. 5B), generated by knock-in at the endogenous *ndufa4l2a* locus (Fig. S5B).

*frzb* reporter-positive pericytes were first detected by *in vivo* imaging at 6.5 dpf, where they were closely associated with the mesencephalic veins (MsVs) (Fig. 5A,B). These cells were most prominent around 15.5 dpf and became less frequent thereafter (Fig. 5A–C), consistent with the scRNA-seq results (see Fig. 4C). *frzb*+ pericytes were also observed on the dorsomedial surface of the forebrain in juvenile and adult fish (Fig. S5C–E). Notably, under steady-state imaging, persistent *frzb* reporter expression was not observed in established intraparenchymal pericytes outside active ingress events. In addition, *frzb* reporter expression was absent from pericytes along other pericerebral vascular structures, including the choroidal vascular plexus (CVP) and basilar communicating artery (BCA), at any developmental stage examined (Fig. S5F–H) [64]. Together, these findings suggest that MsV-associated *frzb*+ pericytes emerge during early larval stages and peak at late larval stages, whereas a spatially restricted forebrain population persists into juvenile and adult stages (Fig. 5D).

To further investigate the dynamics of *frzb*+ pericytes during development, we performed multiplexed time-lapse imaging in fish carrying *frzb*, pan-pericyte (*ndufa4l2a*), and EC reporters (Fig. 5B and S5A,B). Stable *frzb* knock-in reporter signal was not detected in established brain parenchymal pericytes under steady-state conditions, whereas time-lapse analysis captured *frzb*+ cells during active intracerebral ingress, followed by progressive downregulation of *frzb* reporter signal. Between 11.5 and 17.5 dpf, a period marked by dynamic changes in the Type-B pericyte population (see Fig. 4C), we observed expansion of *frzb+* pericytes on the midbrain surface (Fig. S6A). This was followed by a progressive decline in *frzb* reporter signal as these cells migrated into the brain parenchyma, while remaining labeled by the pan-pericyte reporter (Fig. S6B; Video S5). Intracerebral ingress events were also detected at later stages (17.5–27.5 dpf), although at lower frequencies (Fig. S6C; Video S6). Time-lapse imaging of an additional 10 zebrafish from 11.5 to 27.5 dpf consistently recapitulated these observations (n = 10 fish; 10/10 fish showed ingress events). These observations indicate that intracerebral ingress of pericytes is not confined to the previously described 2.0–4.5 dpf period and can also occur during later development [45].

Together, these observations link the *frzb*-high Type-B transcriptional state to a spatially restricted pericerebral pericyte population and reveal that some of these cells undergo intracerebral entry during later development

## Discussion

Our study provides a stage-resolved resource for brain pericyte maturation and reveals that pericyte development proceeds through transcriptionally and spatially distinct phases. A prominent feature of pericyte maturation is the gradual reduction in inferred cell–cell communication, suggesting a transition from a developmentally active regulatory state to a more stable, maintenance-oriented functional state. Notably, brain pericytes exhibit robust communication with RGs during early development, highlighting a potentially important but underexplored role of pericytes in shaping the neurovascular niche. Interestingly, several canonical signaling pathways known to be critical for pericyte biology, including Pdgfb and Notch3 signaling [11, 27, 33, 37, 40, 42, 43, 45], were not among those showing the most pronounced changes across stages. This suggests that these core pathways may represent maintained signaling axes during pericyte maturation, contributing not only to pericyte development but also to the maintenance of their mature identity and function.

Moreover, we identified a distinct *frzb*-high pericyte subpopulation characterized by an early-stage- and fibroblast-like transcriptional profile. In the human brain, a pericyte subtype enriched in extracellular matrix-associated genes, termed M-pericytes, is significantly reduced in patients with Alzheimer’s disease [46, 65], suggesting that ECM-rich pericyte states may be conserved and disease relevant. Lineage-tracing studies have indicated that trunk pericytes can derive from fibroblasts [66], suggesting that pericytes may transit through a fibroblast-like intermediate state during early development, at least in some anatomical contexts. Consistently, pericytes have also been reported to undergo fibroblast-like transcriptional reprogramming during central nervous system (CNS) injury repair and regeneration [67, 68]. Taken together, these findings lead us to propose that fibroblast-like characteristics may represent an early developmental state of brain pericytes that can be reactivated during regeneration. Further studies will be required to define the functional significance of this fibroblast-like transcriptional program in pericyte biology. Moreover, although we have not defined the functional role of pericyte-derived Frzb, its identity as a secreted Wnt modulator raises the possibility that Type-B pericytes may interact with local Wnt-dependent vascular or meningeal niches. Live imaging further linked the *frzb*-high state to a spatially restricted pericerebral population. A subset of these cells entered the brain between 11.5 and 27.5 dpf, later than the 2.0–4.5 dpf ingress described previously [40, 45]. These observations indicate that pericyte entry is not confined to the earliest larval period, although the developmental contribution and functional significance of this later ingress remain unresolved.

### Limitations of the study

Our study provides a comprehensive transcriptomic resource spanning brain pericyte development from larval to adult stages and establishes a valuable framework for future mechanistic investigations. Several important questions remain to be addressed. First, the transcriptional regulatory network governing pericyte maturation has not been fully elucidated, and the potential regulatory roles of RGs in brain pericyte development have yet to be explored. Second, the age-dependent transcriptional signatures have not yet been validated *in vivo* or *in situ*. Third, the functional significance of *frzb*+ pericyte ingress into the brain and the mechanisms regulating this process remain to be determined. Fourth, the *frzb* reporter does not specifically label pericytes, and its relatively mosaic labeling pattern may prevent the reporter signal from fully reflecting the onset or duration of endogenous *frzb* transcription in pericytes. Finally, the functional role of Frzb in *frzb*+ pericytes remains unclear, and whether *frzb*+ pericytes have intrinsically higher proliferative potential than Type-A pericytes remains to be determined.

## Acknowledgements

We thank Dr. Qian Hu for help with confocal imaging. We thank Qiu-Sui Deng, Min-Jia Chen, and Xiu-Lian Shen for help with dissecting the brains of zebrafish. This work was supported by the Noncommunicable Chronic Diseases–National Science and Technology Major Project (2026ZD0554403 to J.L.); the Brain Science and Brain-like Intelligence Technology–National Science and Technology Major Project (2021ZD0204502 to J.-L.D.); the National Key R&D Program of China (2019YFA0801603 to J.L.); the National Natural Science Foundation of China (32571156 to J.L., 32500724 to H.-X.Z. and 31701265 to X.-L.P.); and the Shanghai Natural Science Foundation (22ZR1469700 to J.L.).

## Data availability

The raw sequencing data generated in this study have been deposited in the Genome Sequence Archive (GSA) at the National Genomics Data Center (NGDC), China National Center for Bioinformation / Beijing Institute of Genomics, Chinese Academy of Sciences (https://ngdc.cncb.ac.cn/gsa), under accession number CRA047211. This paper does not report original computational algorithms. Any additional information required to reanalyze the data reported in this paper is available from the corresponding authors Jiu-Lin Du and Jia Li upon request.

## Competing interests

The authors declare no competing interests.

## Notes

https://ngdc.cncb.ac.cn/gsa

### Competing Interest Statement

The authors have declared no competing interest.

