## Supplementary material for "A stage-resolved single-cell atlas reveals age-dependent dynamics of zebrafish brain pericytes": Supplemental Figures and Legends.docx

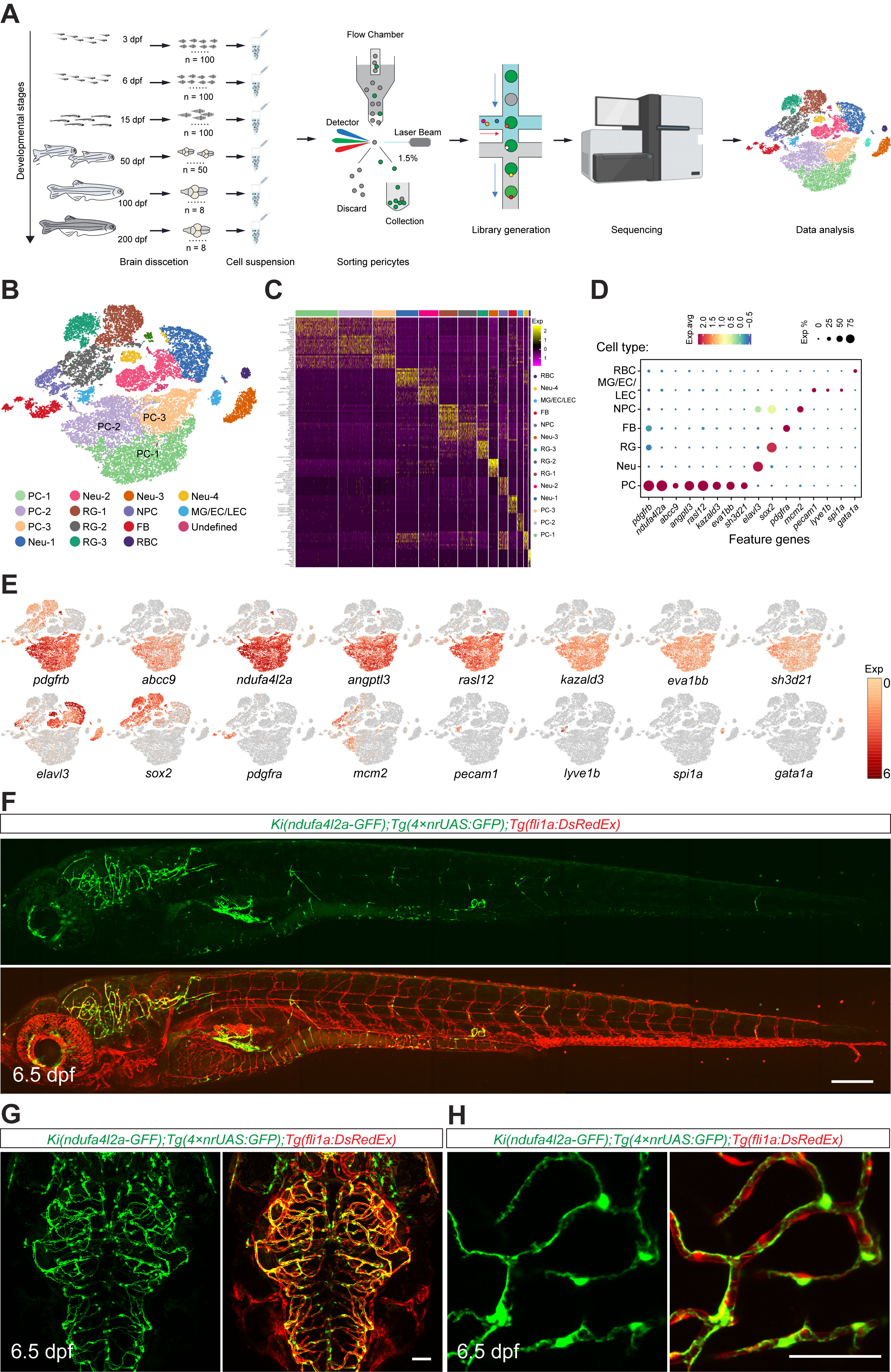

### Fig. S1 scRNA-seq of zebrafish brain pericytes spanning larval to adult stages, related to Fig. 1

(A) Schematic overview of the scRNA-seq (10x Genomics) performed on the brain cells isolated from the *Ki(pdgfrb:GAL4-VP16);Tg(4xnrUAS:GFP)* zebrafish at 3, 6, 15, 50, 100, and 200 days post-fertilization (dpf). Pericytes were enriched by fluorescence-activated cell sorting (FACS).

(B) t-SNE plot displaying seven annotated cell categories and an additional population of undefined cells within the brain samples of the *Ki(pdgfrb:GAL4-VP16);Tg(4xnrUAS:GFP)* zebrafish at 3, 6, 15, 50, 100 and 200 dpf subjected to scRNA-seq. A total of 34,853 cells were obtained, including 15,060 pericytes (PC; including a subset of smooth muscle cells), 8,412 neurons (Neu), 7,245 radial glial cells (RG), 1,213 fibroblast cells (FB), 1,211 neural progenitor cells (NPC), a mixed cluster of 906 cells containing lymphatic endothelial cells (LEC), endothelial cells (EC), and microglia (MG), 305 red blood cells (RBC), and 501 undefined cells.

(C) Heatmap showing top DEGs in different types of cells identified from the scRNA-seq results.

(D) Bubble plot shows the expression patterns of marker genes across different brain cell types, including known pericyte markers (*pdgfrb*, *abcc9*, *ndufa4l2a*), newly identified markers (*angptl3*, *rasl12*, *kazald3*, *eva1bb*, *sh3d21*), and markers for neurons (*elavl3*), RG (*sox2*), FB (*pdgfra*), NPC (*sox2*, *mcm2*), EC (*pecam1*), LEC (*lyve1b*), MG (*spi1a*), and RBC (*gata1a*). Clusters belonging to the same cell type were merged for analysis.

(E) t-SNE plots showing expression levels of marker genes presented in (D).

(F) Example showing the distribution of *ndufa4l2a*+ cells and blood vessels in the whole body of *Ki(ndufa4l2a-GFF);Tg(4xnrUAS:GFP);Tg(fli1a:DsRedEx)* larvae at 6.5 dpf. ECs in red, pericytes in green.

(G) Representative images of the pericytes and blood vessels in the brain of the *Ki(ndufa4l2a-GFF);Tg(4xnrUAS:GFP);Tg(fli1a:DsRedEx)* larvae at 6.5 dpf. ECs in red, pericytes in green.

(H) Representative detail images of the pericytes and blood vessels in the brain of the *Ki(ndufa4l2a-GFF);Tg(4xnrUAS:GFP);Tg(fli1a:DsRedEx)* larvae at 6.5 dpf. ECs in red, pericytes in green.

Images are shown in side view as partial z-projection in (F), and in dorsal view as partial z-projections in (G) and (H). Scale bars, 200 μm in (F), 50 μm in (G) and (H). To generate the whole body images in (F), 8 blocks of individual images of a 6.5 dpf larva were stitched by using the Grid/Collection Stitching Plugin of ImageJ.

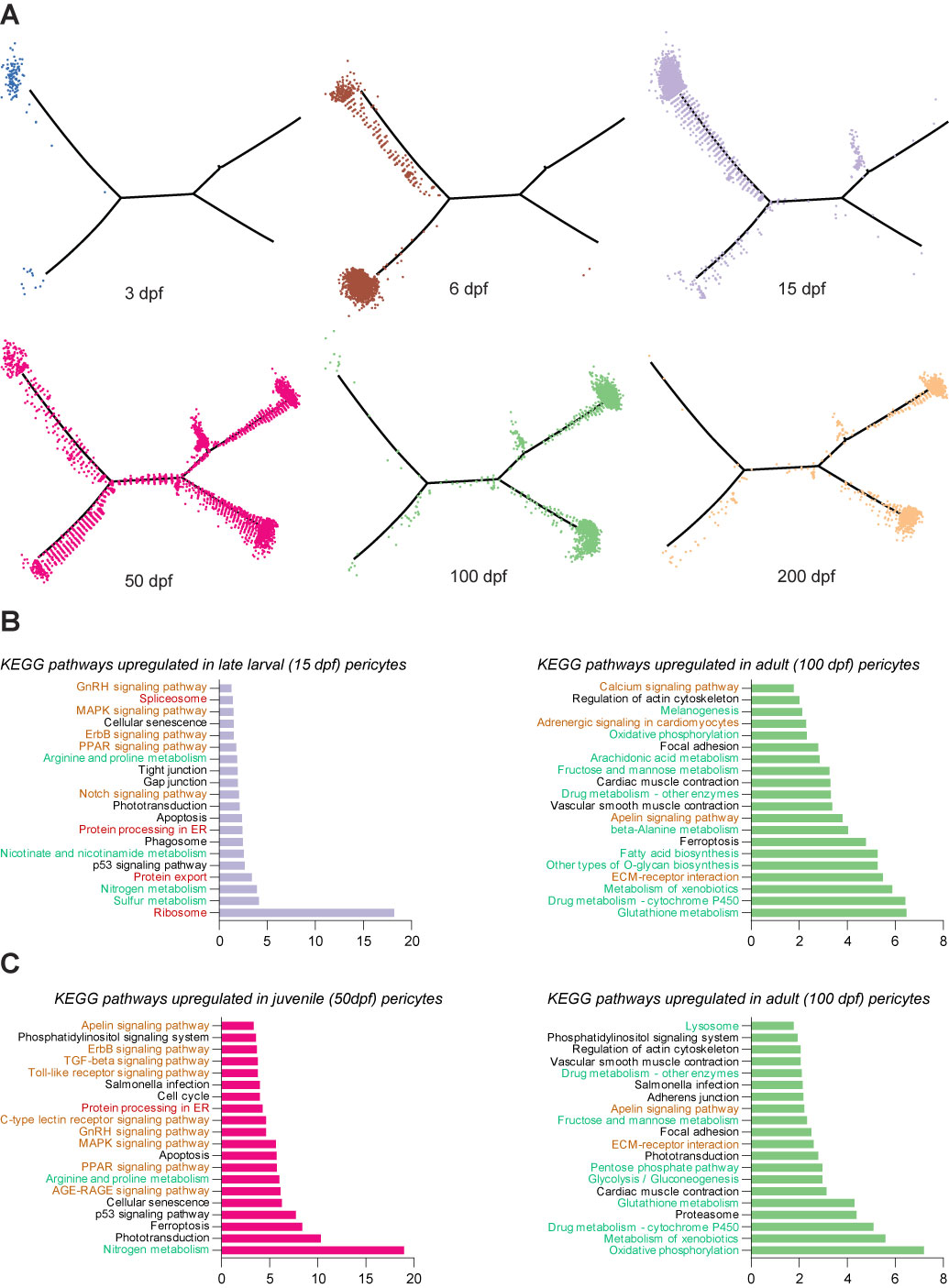

### Fig. S2 Age-dependent transcriptomic dynamics of brain pericytes across development, related to Fig. 2

(A) Distribution of brain pericytes at different developmental stages along the cell trajectory map.

(B) KEGG analysis of feature genes in late larval (15 dpf) and adult (100 dpf) brain pericytes. Protein synthesis-related pathways are shown in red, cell–cell signaling-related pathways in brown, and metabolism-related pathways in green.

(C) KEGG analysis of feature genes in juvenile (50 dpf) and adult (100 dpf) brain pericytes. Protein synthesis-related pathways are shown in red, cell–cell signaling-related pathways in brown, and metabolism-related pathways in green.

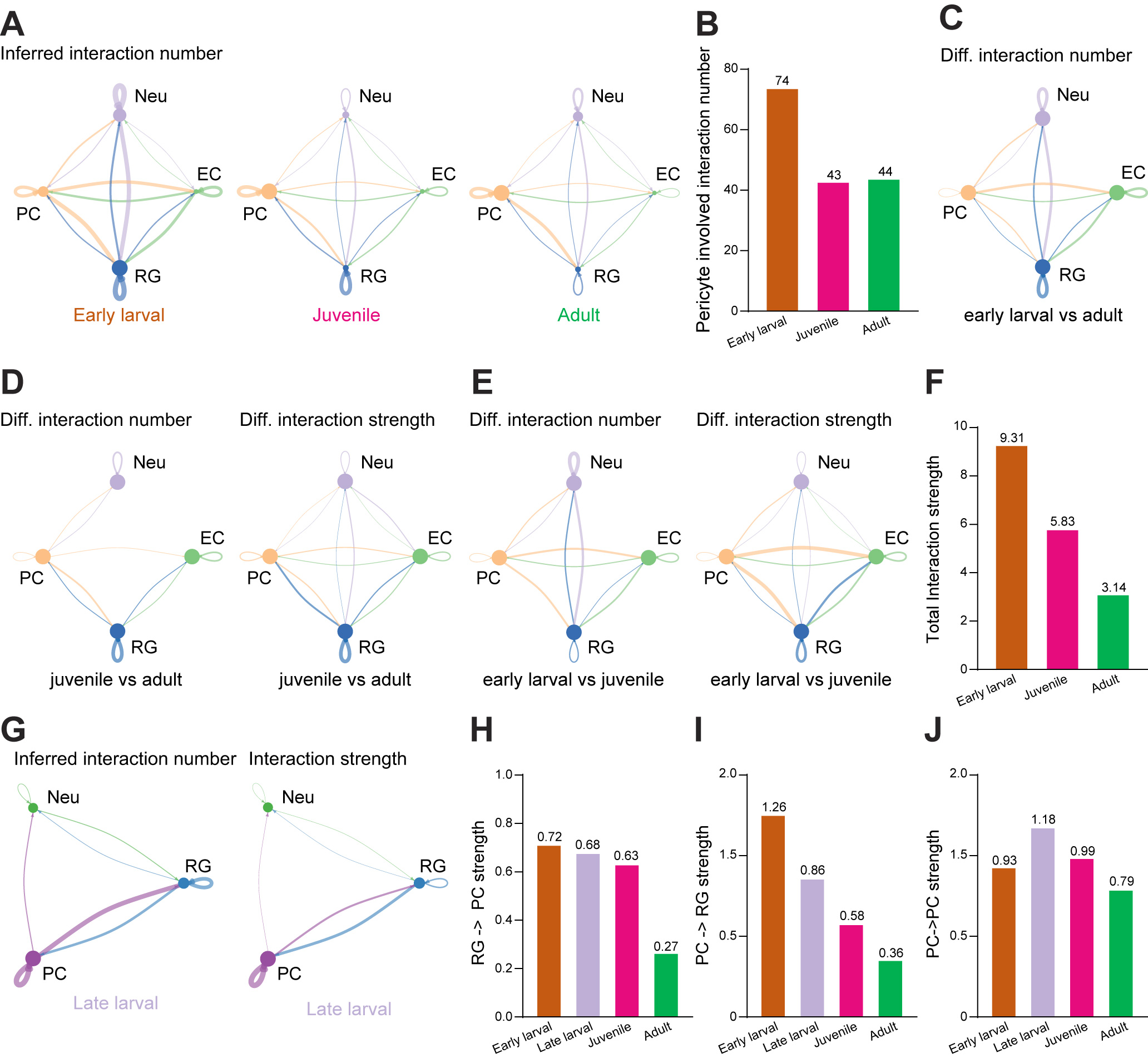

### Fig. S3 Brain pericytes exhibit progressively reduced inferred cell–cell communication across development, related to Figure 3

(A) Cell–cell communication network diagrams showing interaction number among pericytes (PC), endothelial cells (EC), neurons (Neu), and radial glial cells (RG) in early larval (3 and 6 dpf), juvenile (50 dpf), and adult (100 and 200 dpf) brains.

(B) Bar plot showing the number of inferred pericyte-related cell–cell interactions across different developmental stages.

(C) Cell–cell communication network diagram showing the distribution of differential interaction numbers between early larval and adult brain cells.

(D) Cell–cell communication network diagrams showing the distributions of differential interaction numbers and strengths between juvenile and adult brain cells.

(E) Cell–cell communication network diagrams showing the distributions of differential interaction numbers and strengths between early larval and juvenile brain cells.

(F) Bar plot quantifying the total strength of cell–cell interactions among all analyzed brain cell types across developmental stages.

(G) Cell–cell communication network diagrams showing interaction numbers among pericytes (PC), neurons (Neu), and radial glial cells (RG) in late larval (15 dpf) brains.

(H) Bar plot showing inferred RG-to-pericyte signaling strength across different developmental stages.

(I) Bar plot showing inferred pericyte-to-RG signaling strength across different developmental stages.

(J) Bar plot showing inferred pericyte-to-pericyte signaling strength across different developmental stages.

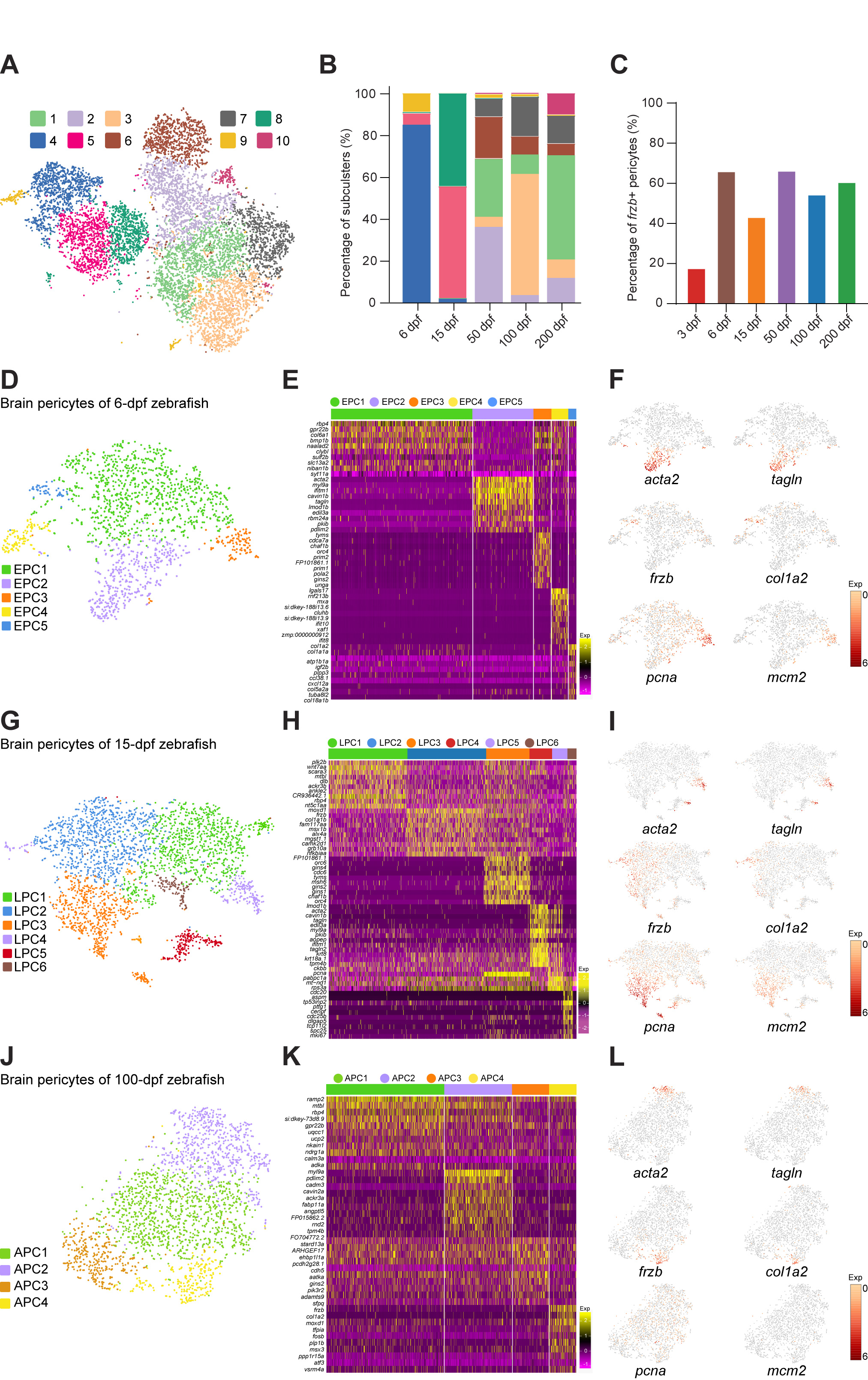

### Fig. S4 Identification of Type-B brain pericytes across development, related to Figure 4

(A) t-SNE plot showing clusters of non-proliferating brain pericytes across all developmental stages.

(B) Proportional composition of non-proliferating brain pericyte clusters across developmental stages. Distinct clusters are color-coded.

(C) Proportion of *frzb*+ pericytes within Type-B pericyte clusters across developmental stages.

(D) t-SNE plot showing pericyte clusters in the 6-dpf brain. EPC1–EPC5, early pericyte clusters.

(E) Heatmap showing top DEGs across pericyte clusters at 6 dpf.

(F) t-SNE plots showing expression levels of SMC markers (*acta2*, *tagln*), Type-B pericyte markers (*frzb*, *col1a2*), and proliferative pericyte markers (*pcna*, *mcm2*) in 6-dpf brain pericytes.

(G) t-SNE plot showing pericyte clusters in the 15-dpf brain. LPC1–LPC6, late-larval pericyte clusters.

(H) Heatmap showing top DEGs across pericyte clusters at 15 dpf.

(I) t-SNE plots showing expression levels of SMC markers (*acta2*, *tagln*), Type-B pericyte markers (*frzb*, *col1a2*), and proliferative pericyte markers (*pcna*, *mcm2*) in 15-dpf brain pericytes.

(J) t-SNE plot showing pericyte clusters in the 100-dpf brain. APC1–APC4, adult pericyte clusters.

(K) Heatmap showing top DEGs across pericyte clusters at 100 dpf.

(L) t-SNE plots showing expression levels of SMC markers (*acta2*, *tagln*), Type-B pericyte markers (*frzb*, *col1a2*), and proliferative pericyte markers (*pcna*, *mcm2*) in 100-dpf brain pericytes.

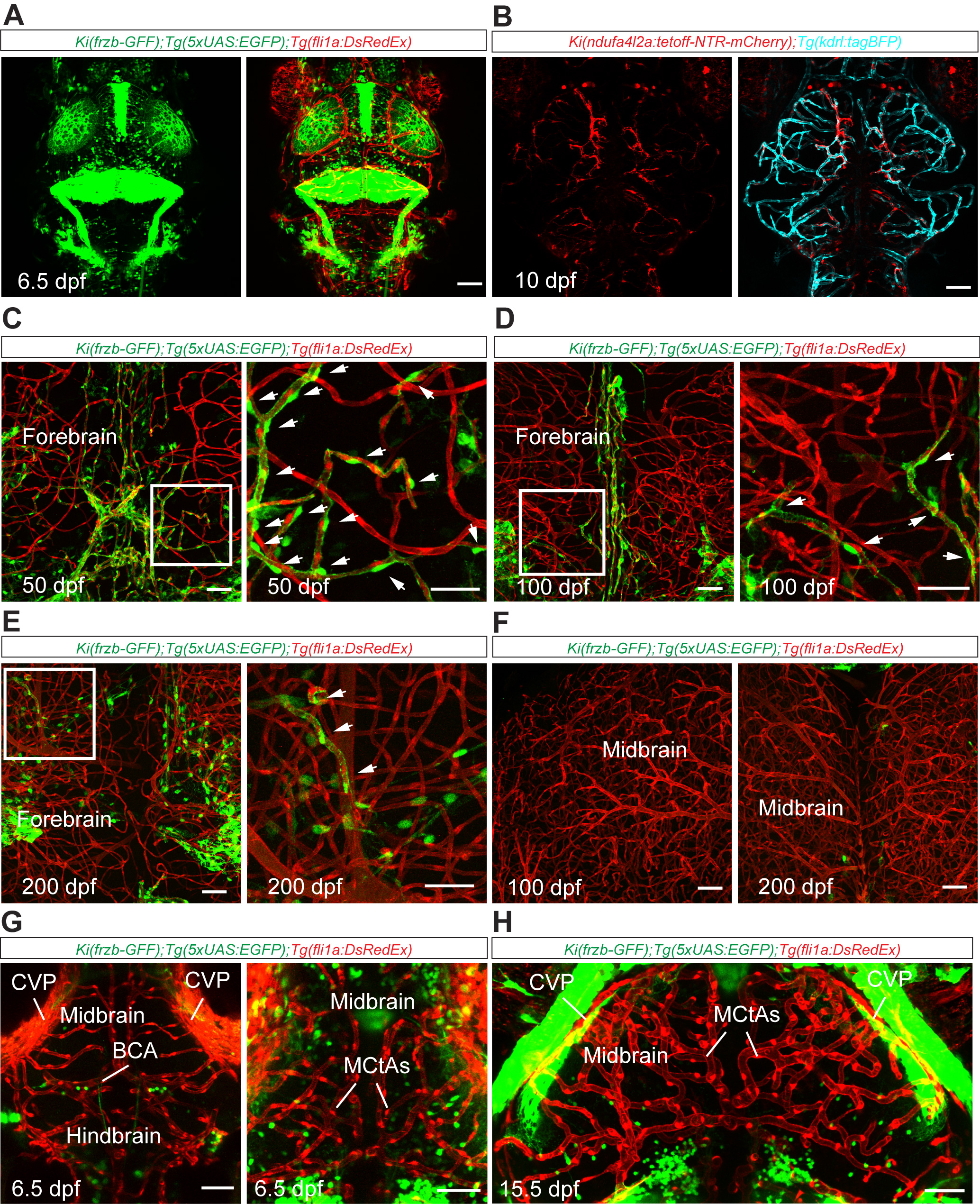

### Fig. S5 Time course and spatial distribution of *frzb*+ pericytes across development, related to Figure 5

(A) Representative images of *frzb* reporter expression and blood vessels in *Ki(frzb-GFF);Tg(5xUAS:EGFP);Tg(fli1a:DsRedEx)* larvae at 6.5 dpf. ECs in red, *frzb*+ cells in green. See also Movie 2.

(B) Representative images of brain pericytes and blood vessels in *Ki(ndufa4l2a:tetoff-NTR-mCherry);Tg(kdrl:TagBFP)* larvae at 10 dpf. ECs in cyan, pericytes in red.

(C–E) Representative images of *frzb*+ pericytes and blood vessels on the dorsomedial surface of the forebrain in *Ki(frzb-GFF);* *Tg(5xUAS:EGFP);Tg(fli1a:DsRedEx)*  fish at 50 dpf (C), 100 dpf (D) and 200 dpf (E). ECs in red, *frzb*+ cells in green. Perivascular EGFP+ cells with pericyte-like morphology were identified as *frzb*+ pericytes.

(F) Representative images showing the absence of *frzb*+ pericytes on the dorsolateral surface of midbrain in 100-dpf fish and on the dorsomedial surface of the midbrain in 200-dpf fish. ECs in red, *frzb*+ cells in green. No EGFP+ cells associated with blood vessels were detected.

(G and H) Representative images showing the absence of frzb+ pericytes along the CVP, BCA, and indicated intraparenchymal vessels at 6.5 and 15.5 dpf.

Images are shown in dorsal view as partial z-projections in (A–H). Scale bars, 50 μm in (A–H).

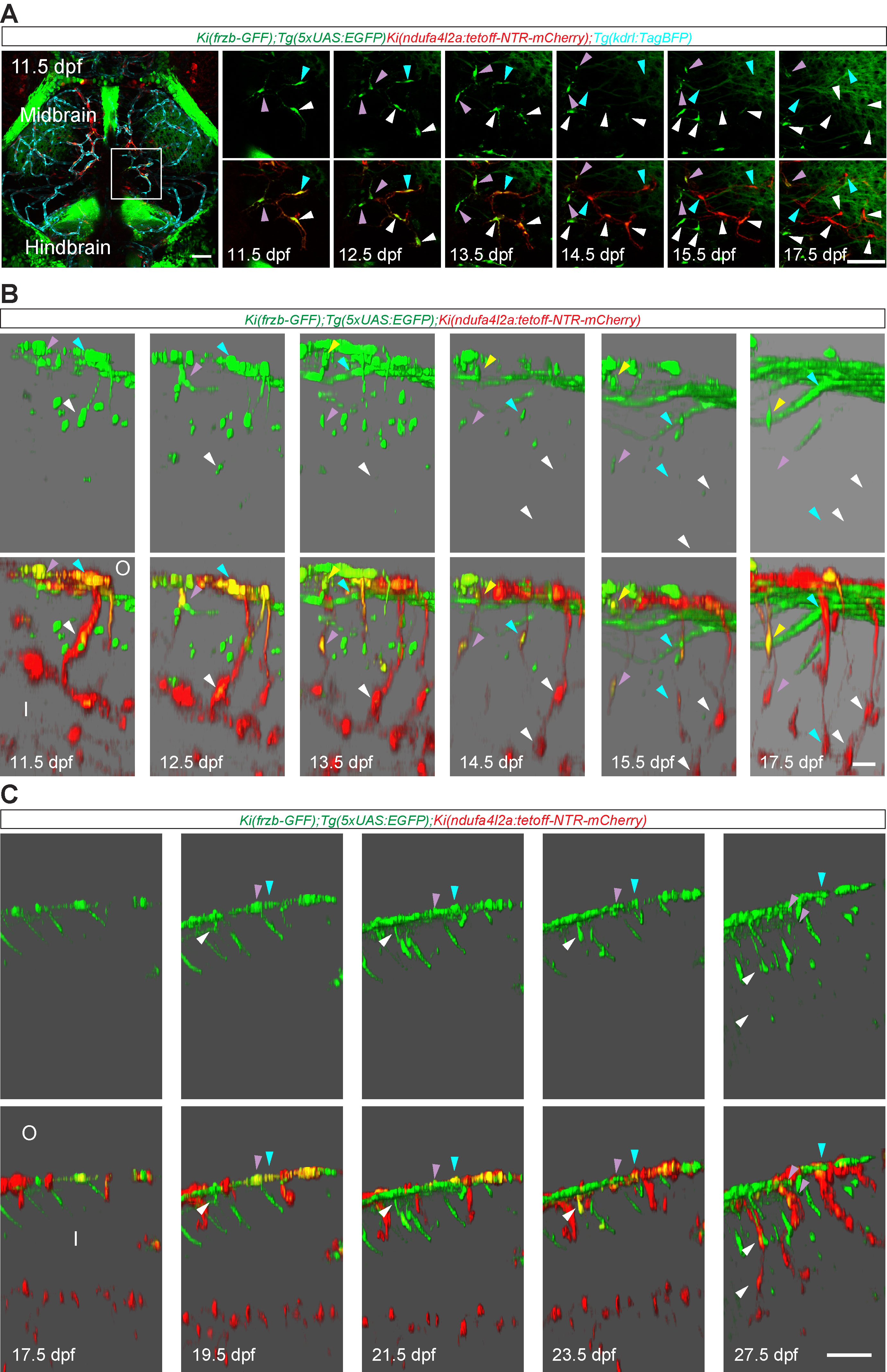

### Fig. S6 Developmental dynamics of *frzb*+ pericyte intracerebral ingress, related to Figure 5

(A) Representative time-lapse images from 11.5 to 17.5 dpf showing the expansion of *frzb*+ pericytes on the mesencephalic veins (MsVs), followed by a progressive reduction of *frzb* reporter signal on the dorsal midbrain surface in *Ki(frzb-GFF);Tg(5xUAS:EGFP);Ki(ndufa4l2a:tetoff-NTR-mCherry);Tg(kdrl:TagBFP)* larvae. ECs in cyan, *frzb*+ cells in green, pericytes in red. Arrows of the same color indicate the same tracked cell lineage.

(B) Representative 3D reconstruction showing migration of *frzb*+ pericytes from the surface into the brain parenchyma, accompanied by progressive downregulation of *frzb* reporter expression during development. The view was manually oriented to a lateral perspective of the same fish shown in (A), and the Clipping tool was applied to isolate the desired sections. See also Movie 5.

(C) Representative 3D reconstruction showing migration of *frzb*+ pericytes from the brain surface into brain parenchyma during 17.5–27.5 dpf. Arrows of the same color indicate the same tracked cell lineage. See also Movie 6.

Images are shown as partial z-projections in dorsal view in (A) and as sagittal-section views in (B) and (C). The imaging datasets in (B) and (C) were reconstructed and analyzed using Imaris software (version 9.0.1, Bitplane), with volumetric rendering performed in Normal Shading mode. The EC channel was omitted from the reconstructions in (B) and (C) for clarity. Arrows of the same color indicate the same tracked cell lineage throughout (A)–(C). O, outside the brain; I, inside the brain. Scale bars, 50 μm in (A) and (C) and 20 μm in (B).

### Supplemental Movie Legends

**Video S1. Expression pattern of the endogenous *ndufa4l2a* reporter, related to Fig. 1**

Representative confocal imaging showing endogenous *ndufa4l2a* reporter expression in *Ki(ndufa4l2a-GFF);Tg(4xnrUAS:GFP);Tg(fli1a:DsRedEx)* zebrafish larvae at 6.5 dpf. The reporter robustly labels brain pericytes, with only sparse reporter-positive cells detected in the trunk. *ndufa4l2a* reporter-positive cells are shown in green, and ECs are shown in red.

**Video S2. Distribution of *frzb*+ pericytes in the early larval brain, related to Fig. 5**

Representative confocal imaging showing *frzb* reporter-positive perivascular cells in *Ki(frzb-GFF);Tg(5xUAS:EGFP);Tg(fli1a:DsRedEx)* zebrafish larvae at 6.5 dpf. *frzb* reporter-positive pericytes are primarily located on the dorsomedial brain surface, particularly along the mesencephalic veins. The reporter also labels non-pericyte cells, including fibroblast-like, neuronal, and glial cells. *frzb* reporter-positive cells are shown in green, and ECs are shown in red.

**Video S3. Distribution of *frzb*+ pericytes in the late larval brain, related to Fig. 5**

Representative confocal imaging showing *frzb* reporter-positive pericytes in *Ki(frzb-GFF);Tg(5xUAS:EGFP);Tg(fli1a:DsRedEx)* zebrafish larvae at 15.5 dpf. Compared with 6.5 dpf, these cells are more abundant on the dorsomedial brain surface, particularly along the mesencephalic veins, with some cells positioned along vessels entering the brain parenchyma. *frzb* reporter-positive cells are shown in green, and ECs are shown in red.

**Video S4. Distribution of *frzb*+ pericytes in the juvenile brain, related to Fig. 5**

Representative 3D confocal reconstruction of an optically cleared midbrain from *Ki(frzb-GFF);Tg(5xUAS:EGFP);Tg(fli1a:DsRedEx)* zebrafish at 50 dpf. *frzb* reporter-positive pericytes are predominantly localized to the dorsomedial brain surface. *frzb* reporter-positive cells are shown in green, and ECs are shown in red.

**Video S5. Longitudinal tracking of *frzb*+ pericyte ingress** **from 11.5 to 17.5 dpf, related to Fig. 5**

Longitudinal 3D confocal imaging of the same *Ki(frzb-GFF);Tg(5xUAS:EGFP);Ki(ndufa4l2a:tetoff-NTR-mCherry)* zebrafish from 11.5 to 17.5 dpf, acquired at approximately 1-day intervals. The video first shows a dorsal overview, followed by lateral 3D reconstructions. *frzb* reporter-positive pericytes are tracked as they move from the brain surface into the parenchyma while retaining the pan-pericyte reporter. *frzb* reporter-positive cells are shown in green, and pan-pericytes are shown in red. Colored arrowheads indicate the same tracked cell lineages across time. Six representative pericyte lineage trajectories are shown.

**Video S6. Continued *frzb*+ pericyte ingress from 17.5 to 27.5 dpf, related to Fig. 5**

This video demonstrates continued intracerebral ingress of *frzb* reporter-positive pericytes during late-larval to post-larval development. Longitudinal 3D confocal imaging of the same *Ki(frzb-GFF);Tg(5xUAS:EGFP);Ki(ndufa4l2a:tetoff-NTR-mCherry)* zebrafish from 17.5 to 27.5 dpf at the indicated time points. The video first shows a dorsal overview at 17.5 dpf, followed by lateral 3D reconstructions. Tracked *frzb* reporter-positive pericytes continue to move from the brain surface into the parenchyma. *frzb* reporter-positive cells are shown in green, and pan-pericytes are shown in red. Colored arrowheads indicate the same tracked cell lineages across time. Three representative pericyte lineage trajectories are shown.

### Table S1 Reagents and resource used in this work.

| **Reagent/Resource** | **Reference or Source** | **Identifier or Catalog Number** |
| --- | --- | --- |
| **Chemicals, peptides, and recombinant proteins** |  |  |
| Tricaine/MS-222 | Sigma | A5040 |
| Low melting point agarose | Invitrogen | 827503 |
| Methylene blue | Sigma | M4159 |
| HEPES | Sigma | H3375 |
| L-cysteine | Sigma | C6852 |
| DPBS | Gibco | 14190 |
| 45% D-glucose | Sigma | G8769 |
| Papain | WBC | LS003126 |
| DNase I | Sigma | DN25 |
| DMEM/F12 medium | Gibco | 11330 |
| FBS | Ausbian | VS500T |
| Cas9 nuclease | NEB | M0646T |
| Other Chemicals | This paper | Table S1 |
| NaOH | Sigma | 221465 |
| Tris base | Merck | 648311 |
| NaCl | Sinopharm | 10019318 |
| SDS | Sangon | A500228 |
| EDTA | Sigma | E5134 |
| Proteinase K | Tiangen | RT403 |
| Quadrol | Sigma | 122262 |
| Urea | Sigma | 15604 |
| Triton X-100 | BBI | A600198 |
| Absolute ethanol | Sinopharm | 10009218 |
| PFA | Sigma | P6148 |
| **Instruments** |  |  |
| Automatic fish housing system | ESEN | N/A |
| Incubator | Scientific Industries | Enviro-Genie |
| Confocal laser microscope | Olympus | FV3000 |
| Cell sorter | Beckman | MoFlo Astrios EQ |
| Spectrophotometer | Thermo Fisher | NanoDrop 2000 |
| Electrophoresis Power Supply | Bio-Rad | PowerPac 300 |
| Gel Imaging System | Tanon | Tanon 2500 |
| Micropipette puller | Sutter | P-97 |
| Stereo microscope | Olympus | SZ61 |
| Stereo microscope | Olympus | SZX16 |
| Manipulator | Narishige | MMN-3 |
| **Critical commercial assays** |  |  |
| PrimeSTAR MAX DNA Polymerase | Takara | R045Q |
| TIANprep Rapid Mini Plasmid Kit | Tiangen | DP105-03 |
| QIAquick Gel Extraction Kit | QIAGEN | 28706 |
| 2x Es Taq Master Mix | CWBIO | CW0690H |
| Hieff Clone Plus One Step Cloning Kit | Yeasen | 10911ES50 |
| **Experimental models: Organisms/strains** |  |  |
| Zebrafish *Ki(pdgfrb-P2A-GAL4-VP16)^ion33d^* | Zi et al. [1] | Jiu-Lin Du Lab |
| Zebrafish *Tg(4xnrUAS:GFP)^c369^* | Akitake et al. [2] | Halpern Lab |
| Zebrafish *Tg(fli1ep:DsRedEx)^um13^* | Lorent et al. [3] | Lawson Lab |
| Zebrafish *Tg(5xUAS:EGFP)^nkuasgfp1a^* | Asakawa et al. [4] | Kawakami Lab |
| Zebrafish *Ki(ndufa4l2a:GAL4FF)^ion213d^* | This paper | Jiu-Lin Du Lab |
| Zebrafish *Ki(ndufa4l2a:tetoff-NTR-mCherry)^ion293d^* | This paper | Jiu-Lin Du Lab |
| Zebrafish *Ki(frzb:GAL4FF-P2A-GAL4-VP16)^ion292d^* | This paper | Jiu-Lin Du Lab |
| Zebrafish *Tg(kdrl:TagBFP)^ion69d^* | This paper | Jiu-Lin Du Lab |
| **Deposited data** |  |  |
| The raw scRNA-seq data of zebrafish brain pericytes at 3 dpf. | Zi et al. [5] | GSA: CRA018308 |
| The raw scRNA-seq data of zebrafish brain pericytes at 6 dpf. | Sun et al. [6] | GSA:  CRA030225 |
| The raw scRNA-seq data of zebrafish brain pericytes at 15, 50, 100 and 200 dpf. | This paper | GSA:  CRA047211 |
| **Oligonucleotides** |  |  |
| Primer: *ndufa4l2a* left arm F (untagged) | Azenta | GTCTCGTTTCTAGTCCAAATATCAA |
| Primer: *ndufa4l2a* left arm R (untagged) | Azenta | GAAATCTGGTCCTTCCTTCTTCAGGTT |
| Primer: *ndufa4l2a* right arm F (untagged) | Azenta | TGAAGACGTCATGATCACTGAGTCAGC |
| Primer: *ndufa4l2a* right arm R (untagged) | Azenta | CACAGTGCTGACGTTTAATCAATGAGTT |
| Primer: *ndufa4l2a* KI seq F | Azenta | GCTGATCCCGCAGTTCTTCTTCATCTGTCT |
| Primer: *ndufa4l2a* KI seq R | Azenta | CTTGTACTGGTAGCTGGGACTGAGCTGGTT |
| Primer: *ndufa4l2a* KI F1 | Azenta | CTTGGATAACACTTAAGATAAATACACTGC |
| Primer: *ndufa4l2a* KI R1-G | Azenta | ATATCAGTCTCCACTGAAGCCAA |
| Primer: *ndufa4l2a* KI R1-T | Azenta | AGAAGTGGGTATGATGCCTGTCCAGCATCTCGA |
| Primer: *frzb* left arm F (untagged) | Azenta | AGCATACCCAGTTCACCCATACCACGTCTTG |
| Primer: *frzb* left arm R (untagged) | Azenta | AGGACCAGGATTTTCTTCAACATCACCAGC |
| Primer: *frzb* right arm F (untagged) | Azenta | ACTGTCCTTGGAAATAAACCACACAGAC |
| Primer: *frzb* right arm R (untagged) | Azenta | GATAAATTTGCTCTTCAGTGTGAAATTTA |
| Primer: *frzb* KI seq F | Azenta | ACACAGCGGATACCCTTCCAGCCACAA |
| Primer: *frzb* KI seq R | Azenta | ACTTTGCAATTTGTACTGTATTTGTGATT |
| Primer: *frzb* KI F1 | Azenta | ACACAGCGGATACCCTTCCAGCCACAA |
| Primer: *frzb* KI R1 | Azenta | ATCCAGAGCGCCGTAGGGGGCGGAGTCGT |
| sgRNA: *ndufa4l2a* KI sgRNA | GenScript | TAGCCACATTGTCAGACTAG |
| sgRNA: *frzb* KI sgRNA | GenScript | CTCCCCATGTCTAGTTGCTC |
| **Software and algorithms** |  |  |
| Loupe Browser v9 | 10x Genomics | https://www.10xgenomics.com/ |
| Cell Ranger v3.1.0 | 10x Genomics | <https://www.10xgenomics.com/> |
| R v3.6.1 | R-project | https://www.r-project.org/ |
| R package Seurat v3.1.2 | Satija Lab | https://satijalab.org/seurat/ |
| R package DoubletFinder v2.0.2 | McGinnis et al. [7] | https://github.com/chris-mcginnis-ucsf/DoubletFinder |
| R package clusterProfiler v3.18.1 | Yu et al. [8] | https://github.com/YuLab-SMU/clusterProfiler |
| DIAMOND v0.9.7 | By Benjamin | https://github.com/bbuchfink/diamond |
| R package ggplot2 v3.2.1 | Wickham et al. [9] | https://ggplot2.tidyverse.org/ |
| R package CellChat v2.1.2 | Jin et al. [10] | https://github.com/sqjin/CellChat |
| R package Monocle2 v2.9.0 | Trapnell Lab | https://cole-trapnell-lab.github.io/monocle-release/ |
| ImageJ v1.8.0 | National Institutes of Health | https://www.imagej.nih.gov/ij/ |
| Imaris v9.0.1 | Bitplane | https://imaris.oxinst.com/ |
